# Steering protein sequence design models towards diverse programmable properties

**DOI:** 10.64898/2026.12.28.777004

**Authors:** Leif Seute, Vsevolod Viliuga, Maximilian Vassen, Samuel Novák, Arne Elofsson, Frauke Gräter

## Abstract

Inverse folding models have become central to protein design. While they are capable of generating *de novo* sequences that realize target structures with atomic accuracy, many applications require sequences to encode functional properties beyond structural compatibility. To address this limitation, protein design campaigns often rely on rational engineering, task-specific retraining or fine-tuning of established sequence design models, and large-scale screening for sequences with the desired properties. In this work, we propose Feynman–Kac steering of autoregressive inverse protein folding models as a training-free, general-purpose method for guiding sequence design towards diverse biophysical properties. Using rewards derived from sequence-based property predictors, simple biophysical descriptors, and co-folding models, we steer ProteinMPNN and LigandMPNN towards high solubility, desired thermostability, low immunogenicity, ligand binding specificity, multistate behavior, and ligand-induced conformational switching. At matched compute budget, Feynman–Kac steering substantially improves sampling of sequences with the desired properties compared to the unsteered models, achieving state-of-the-art performance across a range of computational design tasks.

## 1. Main

Over the past few years, *de novo* protein design has been transformed by the development of powerful deep generative models for sequence and structure. In particular, the RFdiffusion family of models [1–3] has become an established approach for generating *de novo* protein structures in the context of diverse molecular and atomic motif constraints, including interaction with small molecules, nucleic acids, and other proteins. Realizing these structures requires amino acid sequences that encode both the intended fold and the designed function, making sequence design a critical step of design campaigns. Central to this step are autoregressive inverse folding models such as ProteinMPNN [4] and LigandMPNN [5], which generate sequences conditioned on target protein structures and, in the case of LigandMPNN, their molecular environments. Combined with generative models for protein structure, ProteinMPNN and LigandMPNN have enabled the design of thermostable and functional proteins [4, 6], high-affinity and specific protein binders [1, 7, 8], small-molecule- and DNA-binding proteins [5, 9], and even *de novo* enzymes including serine proteases [10, 11] and metallohydrolases [12] with high catalytic efficiency and novel active sites [13].

Despite this remarkable progress, designing *de novo* sequences that both adopt their target structures and exhibit biophysical properties required for function still remains a major challenge [14, 15]. Since most inverse folding models are trained to recover native amino acid sequences from experimentally determined or predicted protein structures [4, 5, 16–18], their training objective primarily enforces sequence-structure compatibility without explicitly incentivizing the model to learn the relationship between sequence and function. Yet functional design often requires sequences that encode complex physico-chemical properties, extending far beyond compatibility with a single static structure. These, for instance, include coupling ligand binding to large conformational changes, discriminating between competing interaction partners, or exhibiting solubility and thermostability under specific conditions. Because inverse folding models by default are not conditioned on such objectives, they often fail to sample sequences with the desired properties [19–21], which remains a major bottleneck in many applications.

One established approach in protein design to address this limitation is to retrain or fine-tune inverse folding models for a particular design objective. For example, SolubleMPNN was trained from scratch on a subset of the PDB excluding transmembrane proteins, biasing sequence generation towards characteristics of soluble proteins [22]. HyperMPNN was trained on predicted structures from hyperthermophiles to favor sequence features associated with thermostability [23], whereas DynamicMPNN proposes an architecture to decode a sequence compatible with multiple structural states [24]. Although task-specific training can enrich generated sequences with the desired properties, retraining for new design objectives requires curated datasets, often accompanied by architectural modifications and extensive hyperparameter tuning, which is computationally expensive, does not generalize across different tasks, and can degrade structural compatibility of the established base models. Moreover, optimizing a model for a single target property does not allow for joint control of multiple, potentially competing objectives that need to be realized within a single sequence.

In this work, we propose FK-MPNN, a general, training-free framework for guiding inverse folding models towards desired biophysical properties at inference time. We extend Feynman–Kac (FK) steering from continuous diffusion models to autoregressive discrete sequence generation. Unlike previous gradient guidance approaches [20, 25], FK-MPNN requires neither differentiable nor noise-aware reward functions, allowing us to steer generations with simple biophysical descriptors, sequence-based property predictors, and co-folding models. We evaluate the proposed FK-MPNN framework on a series of established, practically relevant protein design tasks: enhancing solubility, improving thermostability, reducing immunogenicity, designing for specificity in ligand binding, and designing sequences compatible with multiple conformational states. Without requiring specialized retraining, FK steering of the unconditional model ProteinMPNN is competitive with dedicated models trained on the respective tasks, while steering the specialized models significantly improves their performance, unlocking new state-of-the-art performance across all tasks. We further show that FK-MPNN can jointly optimize multiple objectives, generating sequences predicted to combine high thermostability with low immunogenicity and addressing the challenging, largely underexplored task of designing ligand-induced conformational switches. FK-MPNN is publicly available as a Python package at https://github.com/graeter-group/fk-mpnn and can be readily run with user-defined reward functions to design for objectives beyond the ones proposed in this work.

## 2 Results

### 2.1 FK-MPNN: A steering method for autoregressive sequence generation models

Inference-time guidance offers an alternative to task-specific retraining of generative models by directing the sampling trajectories of a pretrained model towards desired objectives. However, the most established approaches for guiding continuous and discrete generative models require either a dedicated conditional model for classifier-free guidance [26] or a noise-aware and differentiable classifier model for gradient guidance [27]. Feynman–Kac steering, recently proposed for continuous diffusion models by Singhal et al. [28], sidesteps both of these issues by achieving guidance through stochastic resampling along coupled denoising trajectories. We extend Feynman–Kac steering to autoregressive protein sequence generation models, which we refer to as FK-MPNN, enabling the guidance of widely used models like ProteinMPNN and LigandMPNN towards a range of different biophysical properties without retraining.

Given an unconditional autoregressive model, we run multiple parallel decoding processes, each evolving a partially decoded sequence that we refer to as a *particle*. We couple these particles through resampling at regular decoding intervals, using weights derived from their estimated rewards (Figure 1a). Particles with higher estimated rewards are more likely to be retained and replicated, while those with lower rewards are more likely to be discarded, which leads to a tilting of the generated sequence distribution towards higher-reward sequences, as we show in Section 4.1.2. Estimating the reward of intermediate particles is a key challenge since the reward is only defined for fully decoded sequences. We propose a *rollout-lookahead* for estimating the reward of partially decoded sequences, in which each partial sequence is temporarily completed through a full autoregressive decoding rollout (Figure 1a and Section 4.1.3). This strategy is particularly suitable if the autoregressive sampling is inexpensive compared to the reward calculation, which is typically the case for inverse folding models guided by protein property predictors. We describe the theoretical foundations of the approach along with technical details in Section 4.1.

**Fig. 1.**
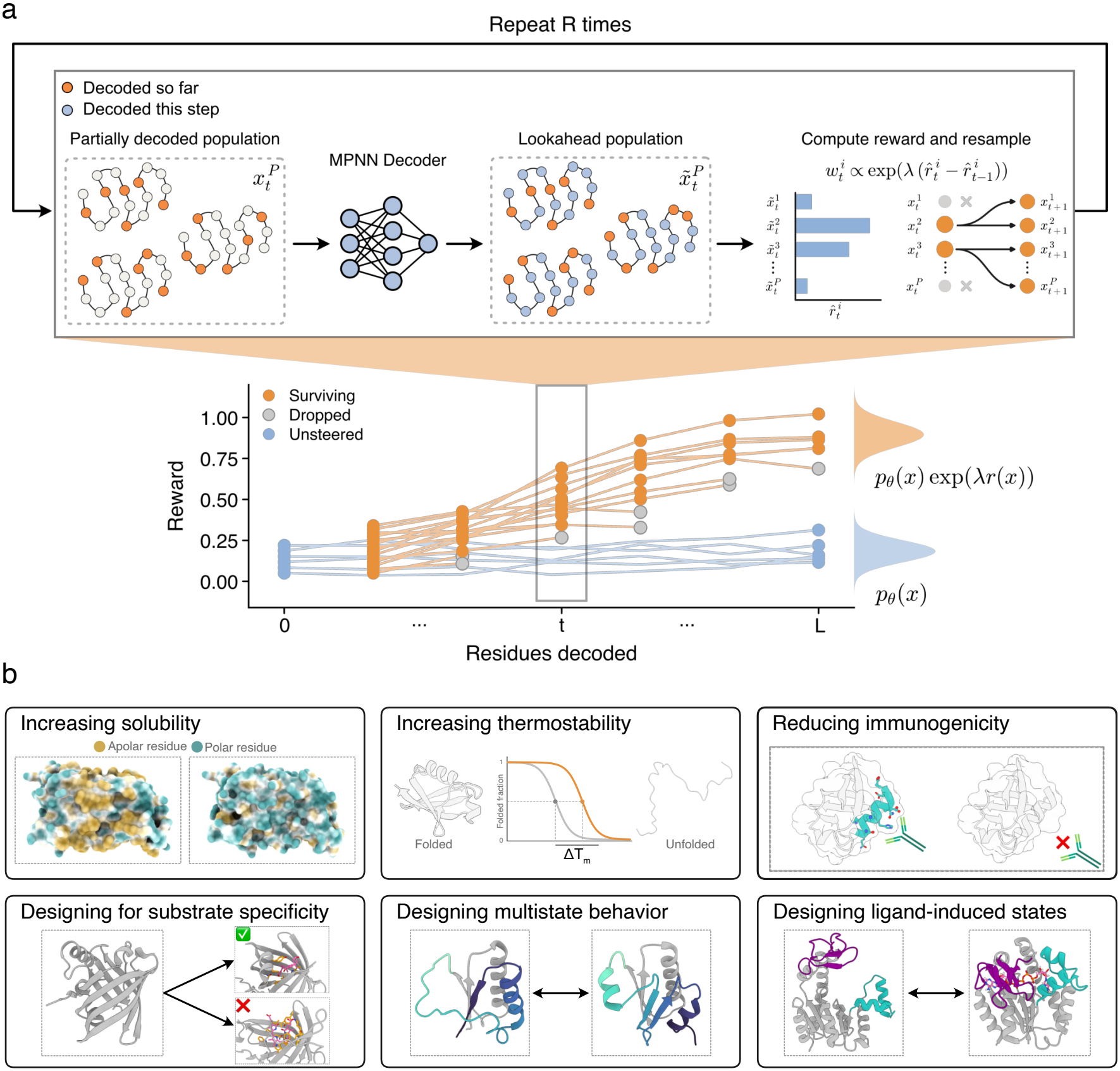
Overview of FK-MPNN. (a) A population of particles, each representing a partially decoded protein sequence 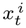, is propagated through an autoregressive sequence generation model. At each resampling checkpoint, partial sequences are fully decoded, yielding lookahead sequences 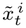 from which intermediate rewards 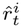 are calculated. These rewards determine weights 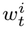 for Sequential Monte Carlo resampling, favoring particles estimated to yield high rewards before decoding resumes. Repeating this resampling algorithm several times along the decoding trajectory yields samples from a reward-tilted sequence distribution *p*_*θ*_(*x*) exp (*λr*(*x*)). (b) Protein design applications of FK-MPNN using objective-specific reward functions addressed in this work.

Since the reward is only used for resampling, it does not need to be differentiable and can, in principle, be derived using any scoring function, from a sequence-based property predictor to a structure prediction model. In particular, we define a set of reward functions to guide sequence generation towards increased solubility and thermostability, reduced immunogenicity, compatibility with multiple conformational states, and ligand-induced conformational switching (Figure 1b). Since steering requires additional reward evaluations compared to unguided sampling, throughout this work, we compare Feynman–Kac steering against what we refer to as a *best-of-N* (BoN) sampling baseline (Section 4.1.7): oversampling the unguided model with the same number of reward evaluations and selecting the sequences with best reward from the sampled set.

### 2.2 Steering for solubility, immunogenicity, thermostability, and combined objectives

Solubility and thermostability are key design objectives for efficient protein production, formulation, and robust biocatalysis [29], while low immunogenicity is critical for limiting unwanted immune responses to protein therapeutics [30, 31]. We applied FK-MPNN to design sequences with high solubility, on-demand thermostability, and low immunogenicity using application-specific reward functions, and compared against ProteinMPNN and dedicated specialized models trained for the respective objective. We first establish that FK steering achieves state-of-the-art performance on all three target properties while maintaining or recovering high predicted structural compatibility. Importantly, we further demonstrate that multi-objective FK steering unlocks sequence space not reached by unsteered models, yielding designs with both high predicted thermostability and low immunogenicity. These findings also hold upon evaluation with alternative independent predictors for immunogenicity and thermostability (Section A9).

#### Solubility

We first evaluate FK-MPNN on the task of solubilizing transmembrane folds, previously addressed by Goverde *et al*. [22] through training SolubleMPNN on a soluble subset of the PDB. Our reward combines the negative fraction of solvent-exposed apolar residues, a proxy for aqueous solubility [32], with structural compatibility assessed by refolding with Chai-1 in single-sequence mode [33] (Section 4.2.1). Further, the reward incentivizes charged residues on the surface, in particular negative charges, which has been shown to correlate with high solubility [34, 35]. We selected five transmembrane folds and compared FK-steered ProteinMPNN and SolubleMPNN with their respective best-of-*N* baselines, generating 1,000 sequences per target with FK steering and 5,000 sequences per target with the unsteered models, of which we pick the best 1,000, such that the number of computationally expensive reward evaluations is matched (dataset in Section A8).

Across the full sampled populations and among the top 20 ranked designs, FK steering of ProteinMPNN substantially reduces the exposed apolar fraction relative to unsteered sampling without compromising structural self-consistency (Figure 2a). The specialized model SolubleMPNN achieves slightly more favorable surface polarity overall but shows reduced structural compatibility, with substantially higher scRMSD among its 1,000 best designs. Applying FK steering to SolubleMPNN recovers structural self-consistency while further reducing apolar exposure, achieving state-of-the-art performance on the task. Representative designs are shown alongside their native counterparts in Figure 2b. We report the full panel of results in Section A8, Table A7 and Figure A7.

**Fig. 2.**
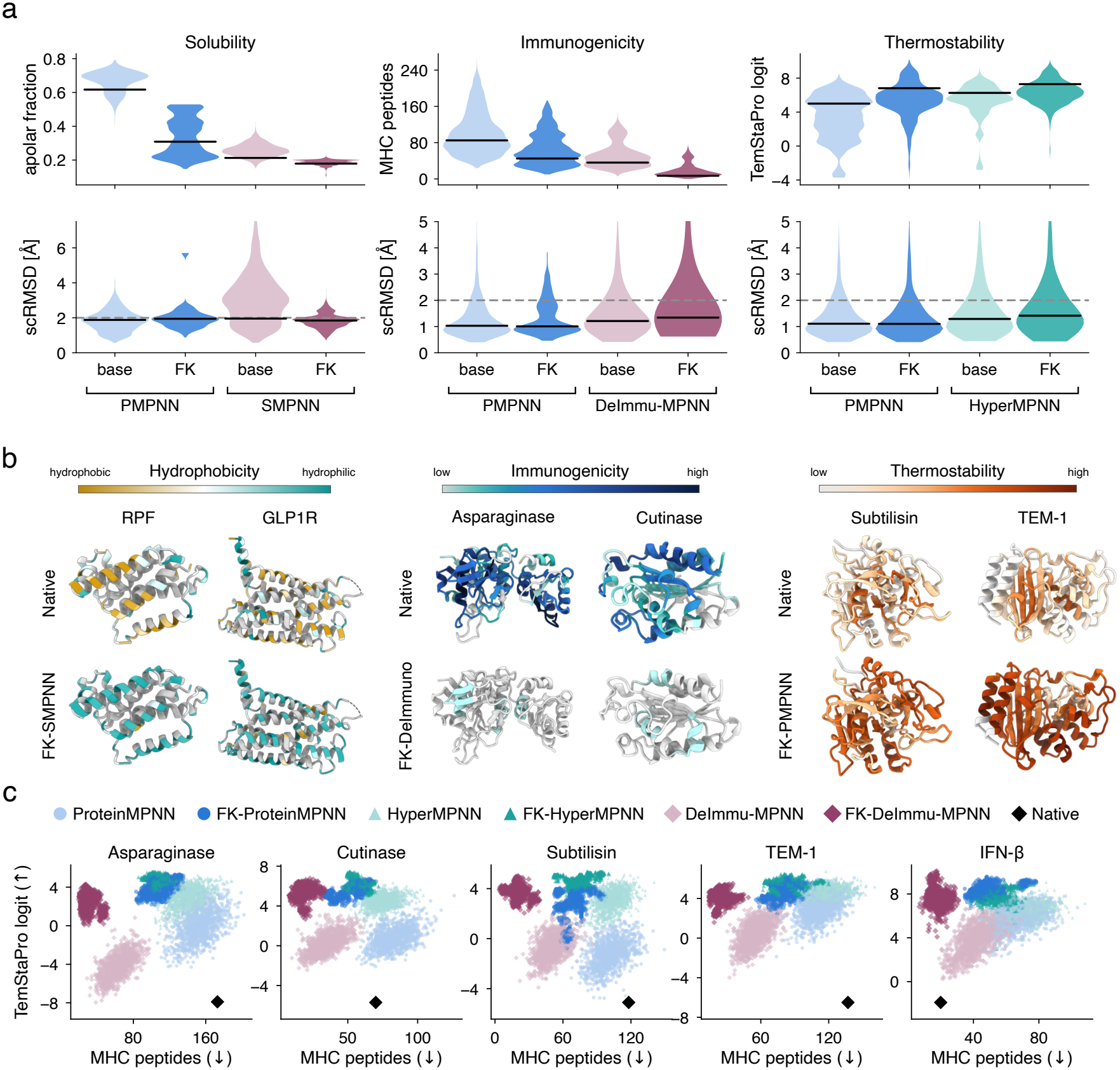
Single- and multi-objective FK steering for solubility, immunogenicity, and thermostability. (a) Distributions of exposed apolar fraction, predicted MHC-I and MHC-II epitope counts, and TemStaPro thermostability logits (upper row), with corresponding self-consistency RMSD (scRMSD) distributions (lower row), pooled across the target proteins for each task. Violins indicate all FK designs and the same number of top ranked designs (best-of-*N*) of the unsteered models, horizontal lines indicate the median across the top 20 designs per target protein, averaged over all targets. (b) Native structures and selected FK-steered designs for hydrophobicity, immunogenicity, and thermostability tasks. (c) Joint distributions of predicted epitope counts and thermostability logits under multi-objective steering for five representative targets. Black diamonds indicate native sequences.

#### Immunogenicity

We next apply FK-MPNN to jointly reduce predicted MHC-I and MHC-II epitope presentation as a measure of immunogenicity. Existing specialized approaches include CAPE-MPNN [36] and DeImmu-MPNN [37], which fine-tune ProteinMPNN to reduce MHC-I presentation and joint MHC-I and MHC-II presentation, respectively. Our reward penalizes predicted presentation using position-weight-matrix surrogates, while final designs are evaluated with NetMHCpan-4.2 and NetMHCIIpan-4.3 [38, 39] (Section 4.2.2). We assembled a dataset of 22 proteins, including targets of therapeutic and biomedical relevance such as asparaginase, cutinase, subtilisin, and TEM-1 *β*-lactamase, and compared 1,000 FK-steered designs with 20,000 sequences generated by unsteered models at matched numbers of reward evaluations (details in Section A8).

FK steering of ProteinMPNN substantially reduces predicted epitope presentation relative to unsteered sampling, both across the full sequence populations and among the top 20 ranked designs (Figure 2a). FK-steered ProteinMPNN nearly matches the immunogenicity reduction achieved by the specialized model DeImmu-MPNN while yielding better structural consistency. Crucially, applying FK steering to DeImmu-MPNN produces top-ranked designs predicted to be nearly non-immunogenic under the considered allele panel, with MHC-I and MHC-II epitope counts approaching zero at only a slight decrease in structural self-consistency. Per-target results are reported in Section A8, and additional comparisons with CAPE-MPNN for MHC-I presentation in Section A10.

#### Thermostability

We then asked whether FK-MPNN could steer sequence design towards higher predicted thermostability, using the same target proteins as in the immunogenicity experiments. We compared FK-steered ProteinMPNN with unsteered sampling and HyperMPNN, a specialized model trained on predicted structures of proteins from hyperthermophilic organisms [23]. We assess thermostability as the mean predicted logit from thermostability predictor TemStaPro at 60, 65, and 70 °C [40], with sampling budgets matched by the number of reward evaluations (Section 4.2.3), yielding 400 sequences per target for FK steering and 8,000 sequences per target for the unsteered models.

FK steering shifts the ProteinMPNN sequence population towards higher predicted thermostability while generally retaining structural self-consistency, with improvements also evident among the top 20 ranked designs (Figure 2a). FK-designs for two representative proteins are shown alongside their native counterparts in Figure 2b. At the individual-target level, FK-steered ProteinMPNN achieves higher median scores among the top 20 designs than best-of-*N* ProteinMPNN on all 22 targets and outperforms HyperMPNN on 17 (Figure A4). Notably, FK-steered ProteinMPNN even matches the performance of FK-steered HyperMPNN, despite lacking task-specific training (Figure 2a). While increasing thermostability is a primary objective in biocatalysis and industrial processes operating at high temperatures [41, 42], applications to temperature-responsive proteins and biomaterials motivate explicit control over thermal transitions in designed proteins beyond thermostabilization alone [43, 44]. We therefore combined two melting point predictors, TemBERTure and DeepSTABp, to steer designs for the hyperthermostable Top7 fold towards a specific target melting temperature of 42.5 °C. FK-steered designs approached this target according to both predictors while retaining structural self-consistency, whereas compute-matched best-of-*N* designs remained in the predicted hyperthermostable range (Section A5 and Figure A3).

**Fig. A1.**
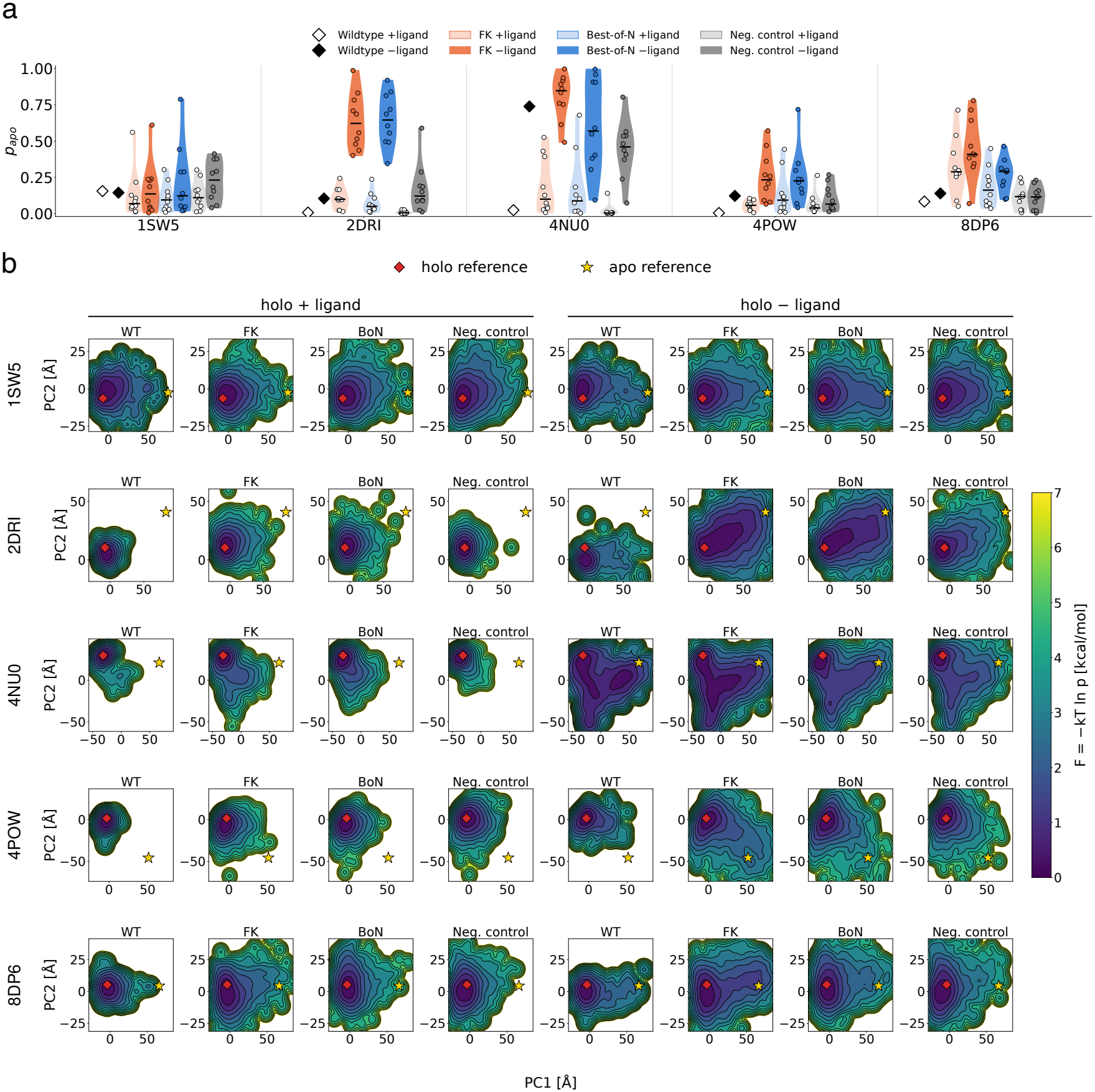
BioEmu2 evaluation of ligand-induced conformational switching across five ligand-induced state switching targets. (a) Distributions of the apo-like fraction (*p*_apo_) across the top 10 FK-steered and best-of-*N* designs and 10 negative controls designed for the holo-state, with the ligand retained or removed. Points indicate individual designs. States are classified as either apo-like or holo-like, such that *p*_holo_ = 1 − *p*_apo_. (b) Free-energy surfaces (*F* = −*k*_B_*T* ln *p*) of the corresponding BioEmu2 ensembles with the ligand retained (left) or removed (right), expressed in terms of 2 principal components. For each target, all ensembles are projected onto the first two principal components (PC1 and PC2, in Å) computed from the wild-type ensemble initialized from the holo conformation without the ligand. Red diamonds and yellow stars indicate the holo and apo reference structures, respectively.

**Fig. A2.**
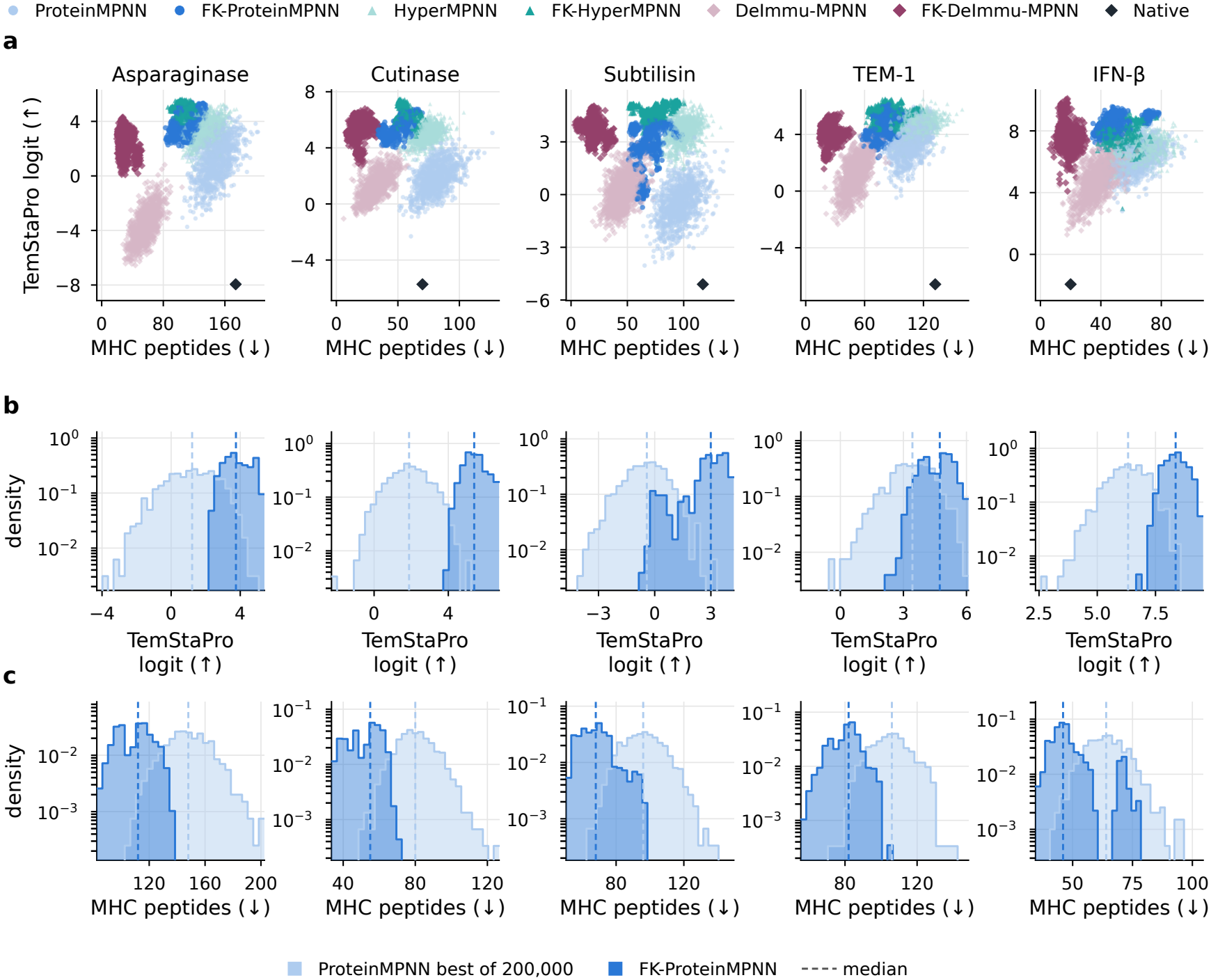
Unsteered oversampling at ten times the sampling budget of FK steering. (a) As Figure 2c, but with every unsteered population chosen as the best 1,000 of 200,000 sequences instead of 20,000. (b, c) Densities of the two objectives for ProteinMPNN alone, comparing the best 1,000 of 200,000 unsteered draws (light blue) with the FK-steered designs (dark blue), with dashed lines indicating the respective medians.

**Fig. A3.**
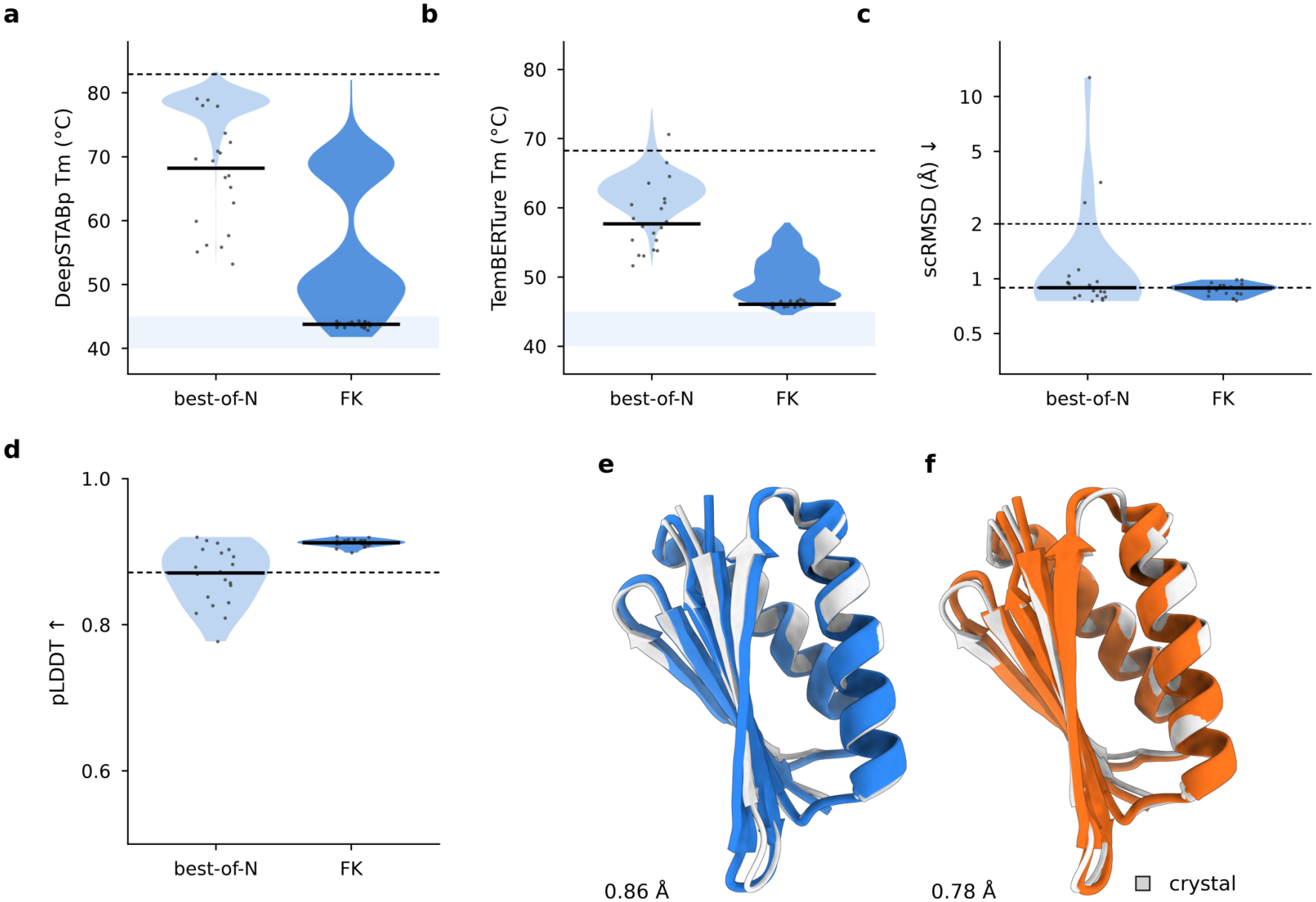
Tuning the melting temperature of Top7 towards a target window. a,b: Predicted melting temperatures (*T*_m_) from DeepSTABp (a) and TemBERTure (b) for top designs generated by best-of-*N* ProteinMPNN and FK-ProteinMPNN. Shaded blue bands mark the 40–45 °C target window and horizontal dashed lines indicate the predicted *T*_m_ of native Top7. c,d: Structural fidelity and folding confidence of the selected designs quantified by scRMSD (↓, c) and pLDDT (↑, d), with dashed lines marking the 2 Å designability threshold and native Top7 values. Black horizontal bars in a–d denote medians. e,f: Structural superposition of the experimental Top7 crystal structure (gray, PDB ID 1QYS) with representative designs from best-of-*N* ProteinMPNN (blue, 0.86 Å scRMSD, e) and FK-ProteinMPNN (orange, 0.78 Å scRMSD, f).

**Fig. A4.**
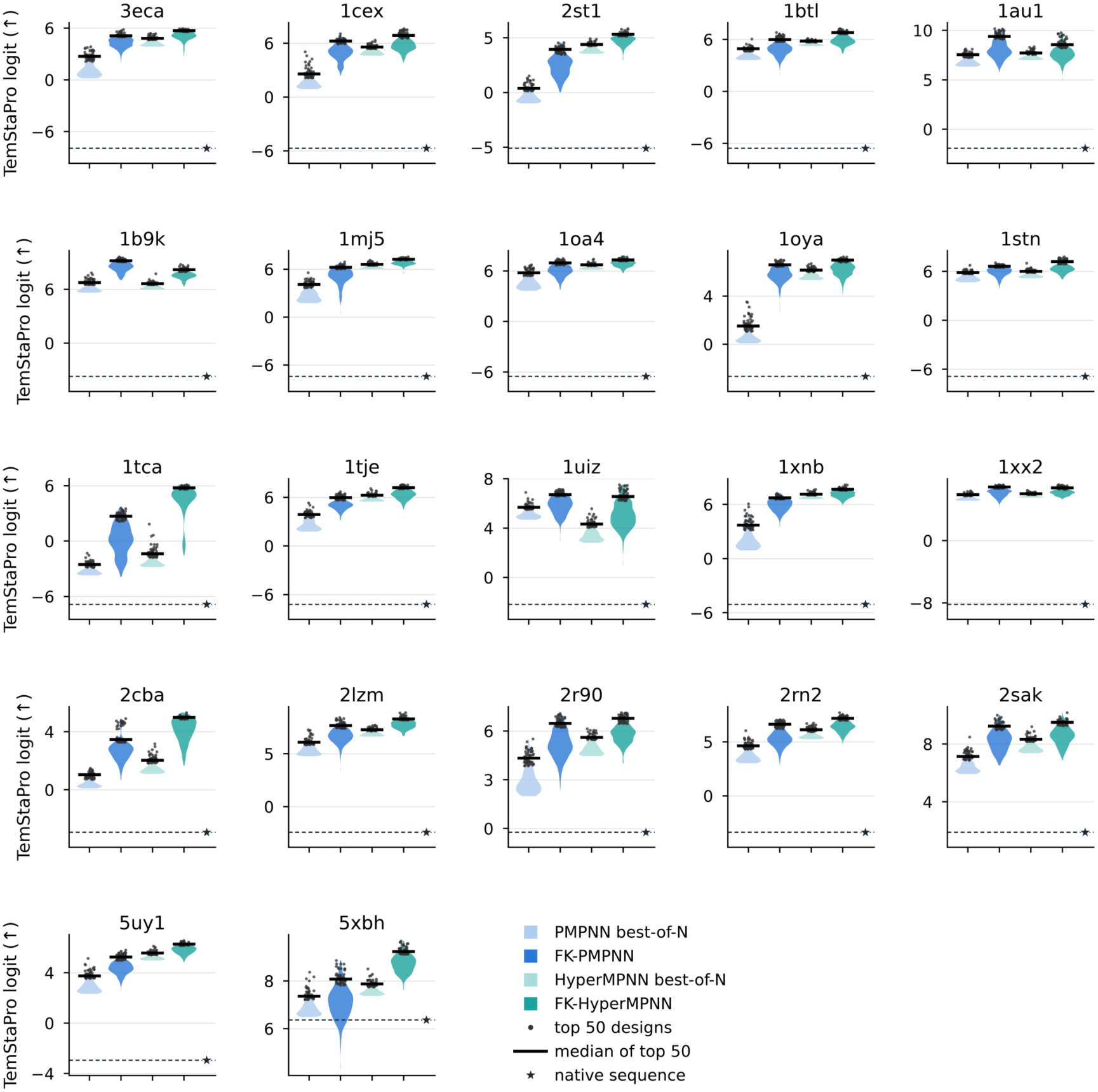
Thermostability steering across all 22 benchmark backbones. Predicted thermostability quantified by the mean TemStaPro pre-activation logit across the 60 °C, 65 °C, and 70 °C heads (↑) for sequences generated across all 22 test backbones (labeled by PDB ID) by compute-matched best-of-*N* ProteinMPNN, FK-steered ProteinMPNN, best-of-*N* HyperMPNN, and FK-steered HyperMPNN. Violin distributions span all generated sequences per method, black points indicate the top 50 designs ranked by predicted thermostability, and horizontal black bars denote medians of the top 50 designs.

#### Multi-objective steering towards high thermostability and low immunogenicity

Protein design campaigns across industrial and therapeutic applications rarely optimize a single property but require designed sequences to satisfy multiple, often competing objectives [45]. The scarcity of training data for multiple properties makes it impractical to train specialized models for every combination of application-specific requirements. At the same time, unguided sampling with post-inference filtering becomes infeasible as the probability to realize several independent requirements within one sequence decays exponentially with the number of requirements. We demonstrate that multi-objective FK steering overcomes this bottleneck through joint optimization of thermostability and immunogenicity, combining the rewards introduced in the corresponding single-property experiments.

We used the same 22 target proteins as in the immunogenicity experiments (Section 2.2), applying joint guidance to ProteinMPNN and the two specialized models, DeImmu-MPNN and HyperMPNN, to generate 1,000 sequences per target with FK steering and 20,000 sequences per target with the unsteered models. Across all three base models, FK steering improves multi-objective performance relative to compute-matched best-of-*N* sampling (Figure 2c; full benchmark in Figure A6). Unsteered DeImmu-MPNN and HyperMPNN favor their respective training objectives, yielding either low predicted epitope presentation or high predicted thermostability. FK steering shifts the sequence distributions towards satisfying both objectives simultaneously. In particular, FK-DeImmu-MPNN retains the low predicted epitope counts while matching the thermostability of HyperMPNN, populating a previously inaccessible design space and resolving the apparent trade-off between the two objectives. Even at a tenfold larger sampling budget, unsteered best-of-*N* sampling does not match FK steering on either objective (Section A4, Figure A2).

### 2.3 Designing ligand binding specificity

Ligand binding proteins often require high specificity for the target molecule, in the sense that they not only need to bind the target, but also discriminate it from chemically and structurally related ligands. For instance, cross-reactivity with a precursor of the target compound can produce false-positive signals or overestimate the target concentration in metabolite biosensors [46], whereas in clinical applications unwanted cross-reactivity of *de novo* designed ligand binders [9] can cause off-target binding, toxicity, and adverse effects in patients. State-of-the-art pocket design methods like LigandMPNN [5] or co-folding-mediated iterative sequence refinement approaches like NISE [47] optimize the sequence only for the binding of the target ligand and do not explicitly prevent binding of other undesired ligands. We applied FK steering of LigandMPNN to this task and defined a contrastive ligand binding objective that rewards high interface confidence for the target ligand and penalizes it for a competing ligand, which we refer to as decoy, using ipSAE scores [48] calculated from Chai-1 predictions in single sequence mode (Section 4.2.5) as a proxy for binding propensity.

We evaluated the approach on the multidrug-resistance repressor RamR – a transcription factor whose effector binding site has previously been targeted to design biosensors for five benzylisoquinoline alkaloids (BIAs) by directed evolution [46]. We ran four design campaigns using three alkaloids: noscapine (NOS) versus papaverine (PAP) and papaverine versus tetrahydropapaverine (THP), with each ligand serving as the target and decoy in reciprocal campaigns. Papaverine and THP have identical heavy-atom compositions and differ only in the saturation of the isoquinoline ring, making them the most challenging pair to discriminate in the directed evolution study of d’Oelsnitz *et al*. [46]. THP is also the immediate biosynthetic precursor of papaverine [46], making binding of papaverine without binding of THP particularly relevant for biosensor applications. We generated 100 FK-steered designs and compared with 100 best-of-*N* sequences selected from 1,000 sampled with the unsteered LigandMPNN to match the compute budget of FK steering.

FK steering with the contrastive ligand binding objective substantially increased ipSAE for the preferred ligand and reduced it for the decoy over unsteered LigandMPNN for all four design campaigns, both across the full sequence populations and among the top 20 ranked samples (Figure 3a). Unsteered LigandMPNN predominantly samples sequences with moderate interface confidence for both ligands and rarely reaches the region of high target and low decoy confidence, whereas FK steering enriches sequences in this region (Figure 3b). Chai-1 structure predictions for the native sequence showed limited discrimination between the paired ligands. For the best FK-steered designs, target ligands had high predicted confidence, with ligand pLDDT values reaching approximately 90, whereas decoy values were substantially lower at approximately 60 (Figure 3c), consistent with the separation observed in interface confidence.

**Fig. 3.**
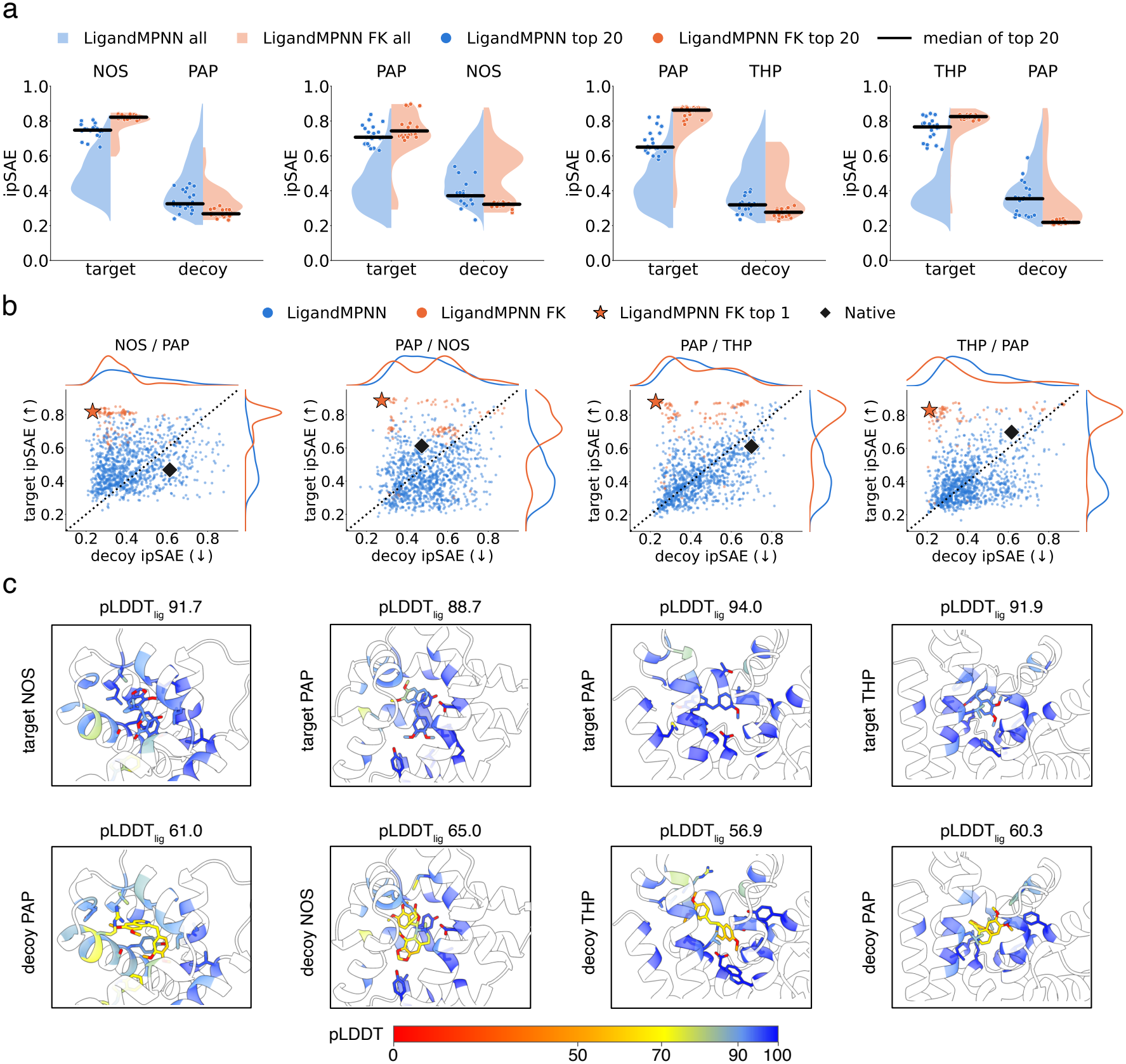
Contrastive ligand binding sequence design for RamR using LigandMPNN and FK-LigandMPNN across four target/decoy ligand pairs: NOS/PAP, PAP/NOS, PAP/THP, and THP/PAP proposed in d’Oelsnitz et al. [46]. (a) Distributions of target and decoy ipSAE scores across all generated sequences. Points indicate the top 20-ranked designs, with black lines marking the medians. (b) Joint distributions of target and decoy ligand ipSAE scores. Stars indicate the top-ranked FK-steered designs and diamonds are the native sequence metrics. (c) Predicted structures of the top-ranked FK-steered designs annotated with a star in (b) with the target ligand (upper row) and decoy ligand (lower row) colored by pLDDT.

### 2.4 Designing sequences with multistate behavior

Multistate proteins encode functions that require transitions between distinct structures, including molecular transport, motor activity, and macromolecular assembly. Designing sequences compatible with multiple conformations remains challenging, and successful campaigns have relied on extensive computational screening, system-specific structural analysis, and targeted mutation searches [49–51]. A state-of-the-art approach is TiedMPNN: a ProteinMPNN inference strategy, in which predicted logits are averaged across target conformations in each decoding step [50]. Guo et al. used this strategy within an AF2-guided workflow to design proteins with experimentally validated conformational switching [51]. More recent approaches include DynamicMPNN, trained jointly on multiple conformations specifically for the multistate design task [24], and multistate-aware structure generation models [52, 53].

We applied FK steering to TiedMPNN with a reward favoring low RMSD to both target states and high mean pLDDT, evaluated using two AlphaFold2 initial guess (AFIG) predictions initialized separately from the respective target conformations to assess compatibility with multiple states [54, 55] as established in [24]. As a benchmark, we used the multistate protein set introduced in DynamicMPNN [24] (see Section A1 for details) and compared 800 FK-steered sequences per target backbone with the 800 best-of-*N* sequences selected from 16,000 unsteered samples, matching the number of reward evaluations. Details on the dataset construction and an extensive sequence-structure compatibility evaluation with AFIG are provided in Section A1.

We find that FK steering shifts the distribution across all designed sequences towards lower RMSD to both target states while maintaining high prediction confidence, outperforming best-of-*N* TiedMPNN and DynamicMPNN (Figure 4a and Table A1). Importantly, for the most challenging targets undergoing a large conformational change of at least 4 Å, both the top 1 and the top 20 ranked FK-steered designs showed lower worst-state RMSD and higher success rates, defined by RMSD ≤ 2 Å and pLDDT ≥ 0.8 for both states (Figure 4b). We further illustrate the performance of FK steering on KaiB and Mad2, whose target conformations differ by 9.5 and 13 Å, respectively, and involve substantial changes in fold topology and long-range contacts (Figure 4d, f). For both proteins, FK steering generates sequences whose structure predictions closely recapitulate both respective target states, outperforming designs obtained by unsteered oversampling (Figure 4c, e).

**Fig. 4.**
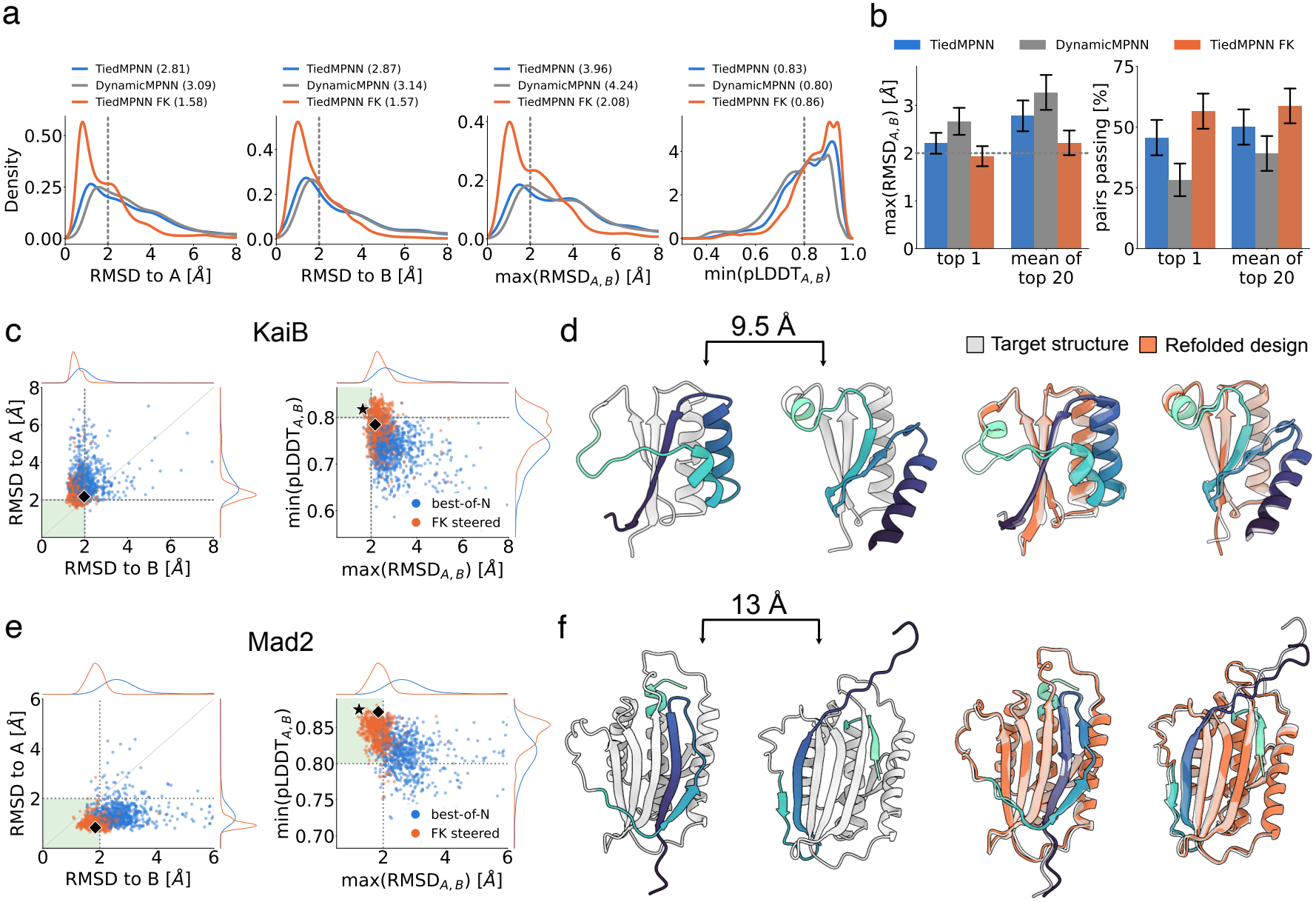
FK steering for multistate sequence design. (a) Distributions of C_*α*_ RMSD to each target state, worst-state RMSD, and minimum pLDDT across both states for all generated sequences, evaluated using AFIG predictions initialized separately from each target conformation. (b) Worst-state RMSD and percentage of target pairs satisfying the success criteria for the top-ranked design and the mean over the top 20 ranked designs, evaluated on proteins whose target conformations differ by at least 4 Å. Success is defined as RMSD ≤ 2 Å and pLDDT ≥ 0.8 for both states. (c,e) Joint distributions of state-specific RMSDs (left) and worst-state RMSD versus minimum pLDDT (right) for KaiB and Mad2, respectively. Stars indicate selected FK-steered designs, diamonds are native sequences, and green shading marks favorable design space. (d,f) Target conformations of KaiB and Mad2 (left), separated by 9.5 and 13 Å C_*α*_ RMSD, respectively, and selected FK-steered predictions superposed on their corresponding targets (right). Target structures are gray, with the regions undergoing the conformational change highlighted as a color gradient. Predicted designs are in orange.

### 2.5 Designing sequences that undergo ligand-induced conformational changes

Proteins undergoing conformational changes upon ligand binding can couple molecular recognition to a downstream signal or functional response, paving the way to design *de novo* sensors of metabolites and toxic compounds, state-specific protein–protein interaction networks, and even allosteric regulation of enzymatic activity. Designing such proteins remains a grand challenge since a single sequence must encode both conformations and the ligand-dependent preference at the same time – a requirement neither single-state design nor ligand-agnostic multistate objectives (Section 2.4) explicitly enforce.

Successful design campaigns thus have typically relied on system-specific knowledge and rational engineering of natural proteins. We evaluate whether FK steering of LigandMPNN can yield sequences that adopt distinct conformations depending on the presence of a small-molecule ligand. We selected five ligand-induced conformational switches from the ProMiSE dataset [56], each comprising an apo/holo structural pair separated by at least 3 Å C_*α*_ RMSD and associated with a distinct ligand: the osmoprotectant-binding protein ProX (1SW5), ribose-binding protein RbsB (2DRI), adenylate kinase (4NU0), opine-binding protein NocT (4POW), and the ergothioneine-binding domain of EgtU (8DP6) (see Section A3). We steered tied LigandMPNN – the same inference strategy as in TiedMPNN (Section 2.4) including the ligand present in the holo target conformation – using Chai-1 predictions in single-sequence mode with and without the ligand, with a reward function defined to favor low RMSD to the corresponding holo and apo target states, high mean pLDDT, high protein–ligand ipTM, and low ligand RMSD to the target pose (see Section 4.2.7 for details), and compared FK-steered designs to unsteered tied LigandMPNN sampling at matched compute.

Across all five targets, FK steering outperforms compute-matched oversampling of tied LigandMPNN in recovering both target conformations in Chai-1 predictions, as reflected by lower median worst-state RMSD across the full sampled populations and among the top 20 ranked designs (Figure 5a and Table A2). FK-steered designs also more closely reproduce the magnitude of the experimental apo–holo conformational change while maintaining generally comparable or higher protein–ligand ipTM and low ligand RMSD. The designs for 4NU0, 2DRI, and 4POW, where FK steering achieves substantially better conformational preference mediated by the ligand, reveal the source of this improvement (Figure 5b,d,f). While both methods generate sequences that closely reproduce the holo state in the presence of the ligand, without the ligand, unsteered designs frequently remain holo-like. A similar tendency is observed for the native sequences of four of the five targets, consistent with previous reports of a preference for holo conformations in structure prediction models, potentially arising from biases in their training data [56, 57]. FK steering instead generates sequences predicted to adopt apo-like conformations in the absence of the ligand while retaining accurate recovery of the holo state in its presence (Figure 5b, d, f). The highest-ranked FK designs closely recapitulate both experimental conformations and the crystallographic ligand pose (Figure 5c, e, g).

**Table A2.** Apo/holo design performance per target for ligand-induced state switching proteins. Values are medians over all designed sequences / over the top 20 sequences.

| Method | RMSD apo [Å] ↓ | RMSD holo [Å] ↓ | max(RMSD<sub>apo,holo</sub>) [Å] ↓ | min(pLDDT<sub>apo,holo</sub>) ↑ | ipTM ↑ | Ligand RMSD [Å] ↓ |
|---|---|---|---|---|---|---|
| *Target 1SW5* |  |  |  |  |  |  |
| Native | 0.75 | 0.44 | 0.75 | 0.93 | 0.44 | 0.93 |
| LigandMPNN | 3.01 / 0.95 | 1.97 / 0.78 | 3.65 / 0.98 | **0.91** / **0.91** | 0.27 / 0.34 | 3.05 / 1.41 |
| LigandMPNN FK | **1.58** / **0.87** | **1.53** / **0.72** | **2.16** / **0.87** | **0.91** / **0.91** | **0.33** / **0.37** | **2.09** / **1.32** |
| *Target 2DRI* |  |  |  |  |  |  |
| Native | 5.76 | 0.92 | 5.76 | 0.88 | 0.86 | 0.53 |
| LigandMPNN | 4.61 / 2.16 | **1.08** / **1.02** | 4.61 / 2.16 | **0.90** / 0.90 | 0.78 / **0.82** | **1.23** / **0.92** |
| LigandMPNN FK | **2.38** / **1.31** | 1.21 / 1.28 | **2.39** / **1.34** | **0.90** / **0.91** | **0.81** / 0.79 | 1.35 / 1.47 |
| *Target 4NU0* |  |  |  |  |  |  |
| Native | 6.17 | 1.06 | 6.17 | 0.90 | 0.60 | 1.11 |
| LigandMPNN | 6.15 / 2.77 | **1.36** / 1.52 | 6.16 / 2.77 | 0.88 / 0.89 | 0.64 / 0.64 | 1.35 / 1.44 |
| LigandMPNN FK | **2.25** / **1.48** | 1.37 / **0.79** | **2.28** / **1.48** | **0.90** / **0.91** | **0.68** / **0.80** | **1.32** / **1.06** |
| *Target 4POW* |  |  |  |  |  |  |
| Native | 4.59 | 0.31 | 4.59 | 0.95 | 0.78 | 0.48 |
| LigandMPNN | 4.11 / 1.53 | **0.99** / **0.87** | 4.14 / 1.53 | **0.92** / 0.92 | 0.52 / 0.53 | 2.46 / 1.79 |
| LigandMPNN FK | **1.77** / **1.10** | 1.26 / 0.88 | **2.06** / **1.12** | **0.92** / **0.93** | **0.59** / **0.73** | **1.99** / **0.99** |
| *Target 8DP6* |  |  |  |  |  |  |
| Native | 4.34 | 0.59 | 4.34 | 0.93 | 0.68 | 1.19 |
| LigandMPNN | 1.90 / 1.12 | 2.66 / 1.04 | 3.15 / 1.20 | 0.91 / 0.91 | 0.36 / 0.42 | 4.01 / 1.65 |
| LigandMPNN FK | **1.89** / **0.93** | **1.49** / **0.75** | **2.17** / **0.95** | **0.92** / **0.92** | **0.40** / **0.51** | **2.42** / **1.39** |

**Fig. 5.**
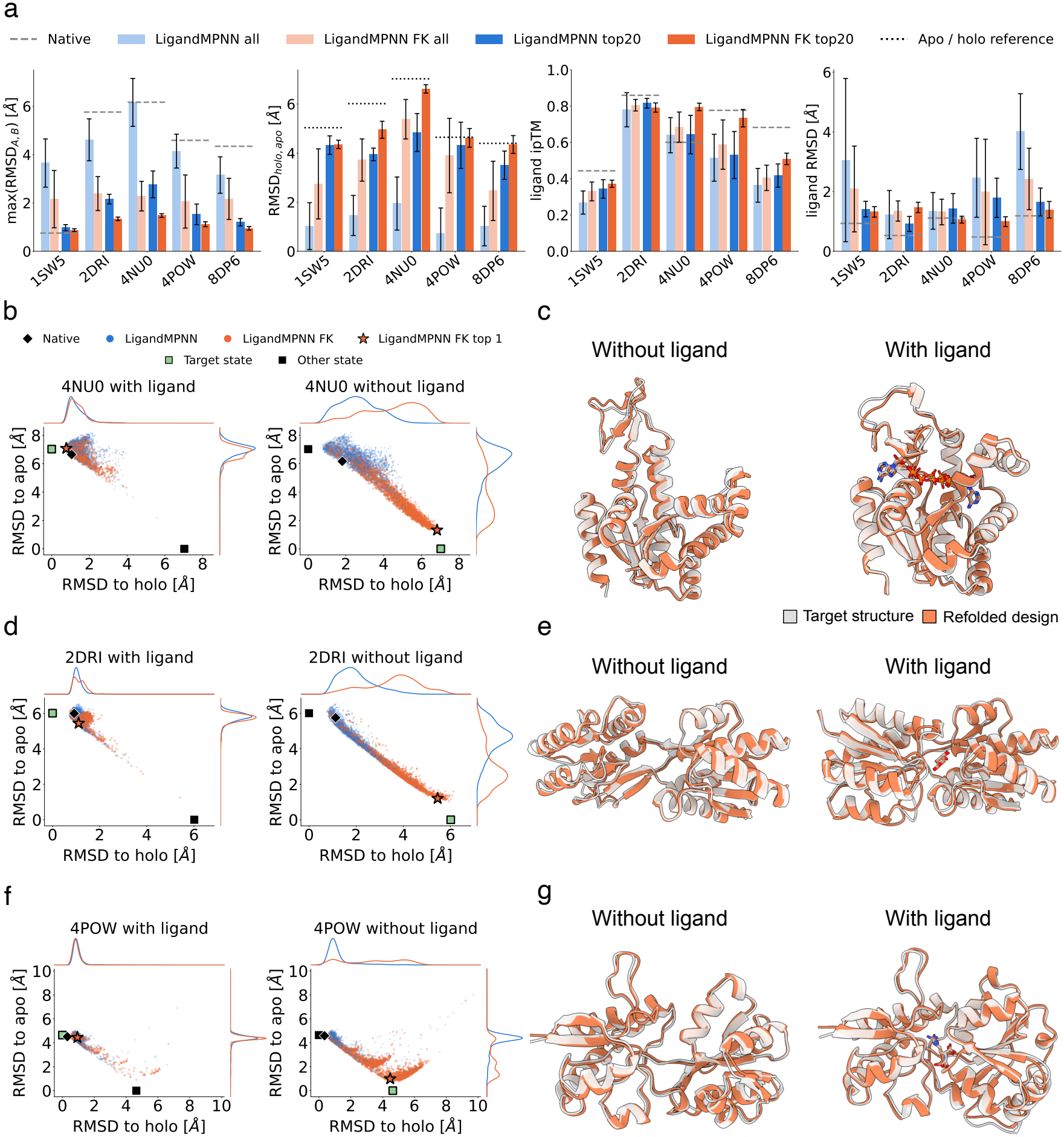
Ligand-induced conformational switching in sequences designed with tied LigandMPNN and FK-LigandMPNN at matched compute. (a) Median worst-of-both-states C_*α*_ RMSD, RMSD between predicted holo and apo conformations, ligand ipTM, and ligand RMSD across all generated sequences (light colors) and the top 20 sequences (dark colors). Dashed gray lines indicate predictions for the native sequence and dotted black lines indicate the reference RMSD values between the experimental apo and holo structures. (b,d,f) C_*α*_ RMSDs of template-free Chai-1 predictions with and without ligand to the holo and apo reference structures for sequences designed for targets 4NU0, 2DRI, and 4POW, respectively. Diamonds indicate native sequence predictions, squares experimental reference states with the respective target state highlighted in green, and stars the top-ranked FK-LigandMPNN design. (c,e,g) Predicted structures of these designs (orange) superposed on the corresponding target structures (gray), without the ligand (left) and with the ligand (right).

In addition, we evaluated the ligand-dependent conformational preferences of selected designs using the generative ensemble model BioEmu2 [58]. Starting from the holo conformation, we ran BioEmu2 covering a total of 1 ms of accumulated lag times for each design under two conditions, with the ligand either retained or removed, and estimated the apo- and holo-state populations based on the fraction of native contacts (see Section A3 for details). As negative controls, we included unsteered designs that Chai-1 consistently predicted to remain holo-like in the absence of the ligand. The BioEmu2-predicted ensembles demonstrate a substantial population shift from holo-like conformations in the presence of the ligand towards apo-like conformations in the absence of the ligand for FK-steered designs, most prominently for 4NU0 and 2DRI (Figure A1a, b). Especially for the challenging shift to apo-preference in the absence of the ligand, FK-steered designs exhibit higher populations of the respective targeted conformations than best-of-*N* designs and the negative controls for the majority of targets.

## 3 Discussion

We introduced Feynman–Kac steering for autoregressive inverse folding models and demonstrated state-of-the-art performance across several important protein design tasks. At matched computational budgets, FK steering makes unconditional models like ProteinMPNN competitive with or superior to specialized approaches for solubility, thermostability, immunogenicity, and multistate sequence design. Importantly, when applied to the specialized models, FK steering again substantially improves their performance across all design tasks considered. For more complex design tasks, such as multi-objective design, ligand-conditioned state switching, and contrastive ligand binding, no specialized inverse folding models exist. FK steering enables sequence design towards these challenging objectives, substantially outperforming large-scale screening of unsteered models. Together, these results highlight FK steering of inverse folding models as a broadly applicable plug-and-play guidance method that accommodates diverse reward functions, from simple property predictors to complex multi-objective rewards incorporating co-folding models.

FK steering, and reward tilting (Eq. (1)) in general, can guide towards sequences that are highly unlikely under the base model, but cannot sample outside of the base distribution’s support. For further design tasks that might require sampling such sequences very far from the base distribution, gradient guidance and conditional training can be readily combined with FK steering to overcome this limitation, as we have already illustrated for the latter in this work by steering specialized models in Section 2.2. Both specialized model training and guidance approaches rely on the accuracy of property prediction models, however, FK steering has an important advantage: future improvements in property prediction models can readily translate to better FK-steered designs since the method is training-free and agnostic to the concrete choice of reward function. While experimental characterization of the designed sequences will be an important next step to assess how the gains in computationally predicted properties translate into the targeted biophysical properties, the *in silico* predictors we report are established and have been broadly validated in experiment [39, 40, 51, 55, 59, 60].

Given the widespread use of autoregressive inverse folding models such as ProteinMPNN, we anticipate that the ability to readily incorporate diverse reward functions through FK steering will facilitate its broad adoption in existing and future protein design workflows. In particular, we see great potential for the presented FK steering method in addressing increasingly complex design tasks that require multiple, potentially competing biophysical properties to be encoded within a single protein sequence.

## 4 Methods

### 4.1 Feynman–Kac steering for autoregressive sequence design models

Feynman–Kac (FK) steering has been recently applied to diffusion models [28] as a method that allows conditional generation without the common obstacles of guiding methods that require retraining, calculating gradients of a reward function, or a noise-aware classifier. We extend FK steering to autoregressive models for protein sequence design, enabling the use of a broad range of reward functions in a plug-and-play fashion.

#### 4.1.1 Reward-tilting

Given a generative model *p*_*θ*_(*x*) and a reward function *r*(*x*) that encodes how well a sample *x* satisfies a given condition, we would like to pull the model distribution towards samples with a high reward, that is to sample from the reward-tilted distribution

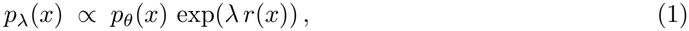

with the tilt-strength *λ* ≥ 0, which recovers the unconditional model for *λ* = 0 and concentrates on the maxima of the reward for large *λ*. It is instructive to see that reward-tilting is closely related to conditional sampling: if the reward is the log-likelihood *r*(*x, c*) = log *p*(*c* | *x*) of a classifier for a property *c* and we set *λ* = 1, the tilted distribution is the conditional distribution,

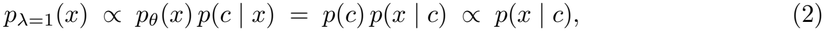

where we used Bayes’ theorem in the second step and absorbed *p*(*c*) in the normalization in the last step. In general, however, the reward does not have to be a log-likelihood, and since it enters Eq. (1) only through its value on fully decoded sequences, it can in principle be any scoring function that maps a sequence to a real number.

#### 4.1.2 Tilting autoregressive models with Sequential Monte Carlo (SMC)

Autoregressive models generate a sample *x* = (*x*_1_, …, *x*_*L*_) of *L* tokens one position at a time, so that the probability distribution of the final sample factorizes along the decoding trajectory,

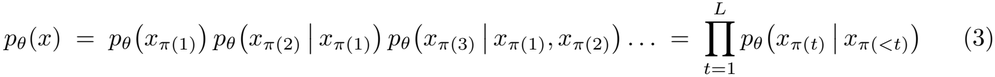

where *π* is the order in which the positions are decoded and *x*_*π*(*<t*)_ denotes the partially decoded sample. The transition probabilities are typically parametrized as a Boltzmann distribution over learned token logits *z*_*θ*_ (*x*_*π*(*<t*)_) with decoding temperature *τ*,

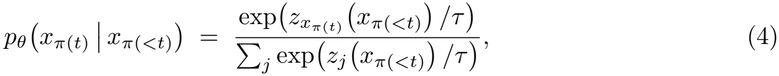

where *j* runs over the token vocabulary.

For tilting *p*_*θ*_(*x*), instead of sampling from Eq. (3) and reweighting the final sequences by the tilt factor post hoc, we tilt the individual transition kernels along the trajectory, yielding better coverage of suitable samples that are rare under the base distribution. This is a common strategy in sequential Monte Carlo methods for rare event sampling, where it can give an exponential advantage over sampling from the final distribution and reweighting afterwards [61, 62]. The tilting of the transition kernels is achieved by multiplying each transition by a potential *G*_*t*_ that depends on the partially decoded sequence *x*_*π*(≤*t*)_, together with an initial potential *G*_0_ that is applied before the first decoding step,

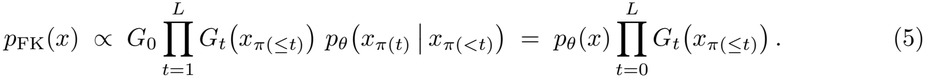

The desired tilted distribution is hence obtained if the product of all potentials along the trajectory yields the tilt factor,

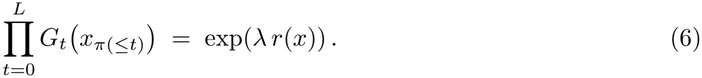

This can be realized by a variety of potential functions, which we discuss in Section 4.1.4. Following Singhal *et al*. [28], who applied this construction to steer diffusion models, this distribution can be approximated by an interacting particle system. Given a set of *P* trajectories that are decoded in parallel, referred to as *particles*, we assign the potential 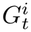 to particle *i* at decoding step *t*, and draw a new set of *P* particles with replacement from the current one with probability

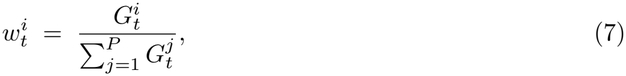

after which decoding resumes from the resampled partial sequences. Promising particles are thereby multiplied and explored further, whereas unpromising ones are discarded already during the decoding process. In the following, we refer to one set of particles as a *population*. Typically, we use 20 ≤ *P* ≤ 50 particles and 5 ≤ *B* ≤ 20 independent populations unless explicitly stated otherwise.

Notably, the decoding trajectories of the partially decoded sequences should not be deterministic, so that duplicated particles can still evolve into different final sequences, which is ensured by the stochasticity of the per-token transition distributions using a sampling temperature greater than zero and, in the case of ProteinMPNN and LigandMPNN, by the random decoding order *π*, which we draw independently for each particle. In general, the particles can be proposed by a distribution different from the base model, compensated by extra terms in the potential [28], however, for simplicity, we restrict ourselves to the case where the proposal and the base model are identical.

#### 4.1.3 Estimating rewards by rollout-lookahead

Evaluating the potentials requires an estimate of the reward of a particle at an intermediate decoding step, while the reward function (Eq. (1)) is defined on complete sequences. For diffusion models, the reward can be estimated from a *one-step lookahead* prediction, which approximates the sample at the end of the trajectory as a linear extrapolation of the model’s predicted update step without additional computational cost [28]. For autoregressive models, such a lookahead estimate based on extrapolation is not available since the update is predicted one token at a time. Instead, we propose to fully decode the partially masked sequence 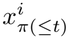 to obtain what we refer to as a *rollout-lookahead* estimate 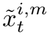,

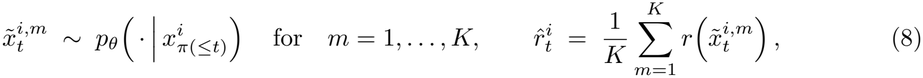

from which we calculate the reward 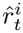 as a *K*-sample Monte Carlo estimate of the expected reward of the particle’s current, partially decoded sequence. In our experiments, we find that a single rollout, *K* = 1, is sufficient to obtain a good estimate of the reward. We draw the rollouts at a decoding temperature *τ*_look_, for which we found maximum-likelihood sampling *τ*_look_ = 0 to perform best in most of our experiments. We report a set of ablations in Section A7.

Importantly, due to the large number of decoding steps required for the lookahead and hence eventually for the reward estimation of the particles, the rollout-lookahead strategy is especially suitable if autoregressive decoding is cheap compared to the evaluation of the reward function. In protein sequence design, this is usually the case: autoregressive inverse folding models like ProteinMPNN and LigandMPNN have lightweight decoding modules that are cheap to evaluate, whereas typical reward functions are derived from more expensive protein property prediction models, co-folding models, or physics-based energy functions.

#### 4.1.4 Choice of potential and resampling schedule

Any family of potentials that satisfies Eq. (6) can be used in principle, with the specific choice depending on empirical performance for the respective application. Following Singhal et al. [28], we consider two families of potentials that are based on the reward estimate 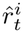 of Eq. (8) and the tilt strength *λ*.

For our experiments, we choose the *difference potential*,

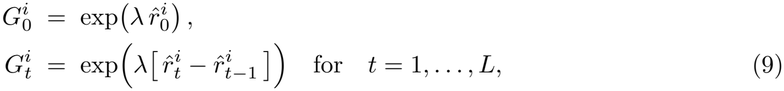

which prefers particles whose reward estimate increases along the trajectory. Its product along a trajectory telescopes,

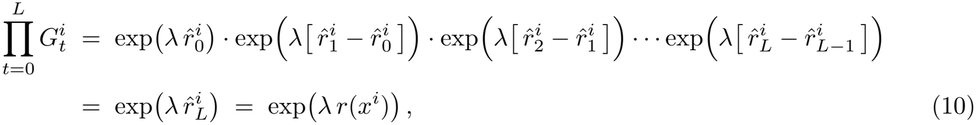

as required, so that Eq. (6) is satisfied.

Another popular choice [63] is the *immediate reward potential*,

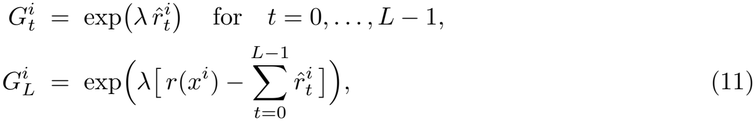

that favors trajectories whose reward estimate is high throughout the decoding. The potential in the final resampling step is chosen to compensate the accumulated reward estimates, so that the product along a trajectory again yields exp(*λ r*(*x*^*i*^)) and Eq. (6) is satisfied.

The construction above still holds if a batch of several subsequent decoding steps is treated as a single transition in Eq. (5). Resampling is hence not strictly required at every decoding step, but can instead follow a schedule that resamples only at *R < L* steps *t*_1_ *< t*_2_ *<* · · · *< t*_*R*_, which is especially beneficial if the reward is expensive to evaluate. In our experiments, we find that a uniform resampling schedule, *t*_*k*_ = ⌈*kL/R*⌉, works sufficiently well and we use *R* = 20 resampling steps for most tasks (see Table 1).

**Table 1.** Feynman–Kac steering hyperparameters for the different design tasks. *λ* is the steering strength applied to the calibrated reward (Section 4.1.6), *P* the number of particles per population, *R* the number of resampling steps, and *B* the number of independent populations. The decoding temperature *τ* is the sampling temperature of the base model and *τ*_look_ that of the rollout-lookahead, where *τ*_look_ = 0 denotes greedy decoding.

| Design task | *λ* | *P* | *R* | *B* | Potential | *τ* | *τ*<sub>look</sub> |
|---|---|---|---|---|---|---|---|
| Solubility | 32 | 200 | 20<sup>*</sup> | 5 | immediate | 0.5 | 0.0 |
| Thermostability | 8 | 20 | 20 | 20 | difference | 0.5 | 0.0 |
| Immunogenicity | 32 | 100 | 20 | 10 | difference | 0.5 | 0.0 |
| Multi-objective | 32 | 100 | 20 | 10 | difference | 0.5 | 0.0 |
| Ligand specificity | 8 | 50 | 10 | 2 | difference | 0.3 | 0.0 |
| Multistate | 4 | 200 | 20 | 4 | difference | 0.5 | 0.0 |
| Ligand-induced switching | 8 | 50 | 10 | 5 | difference | 0.5 | 0.0 |

<sup>\*</sup>For solubility, the expensive scRMSD term of the reward is evaluated only at the last 5 of the 20 resampling steps.

#### 4.1.5 Steering inverse folding models

The autoregressive inverse folding models we steer in this work are based on ProteinMPNN and LigandMPNN [4, 5], for which the tokens represent amino acids, *L* is the number of designed protein sequence positions, and the model is conditioned on a structure *S*, which comprises the backbone coordinates and, for LigandMPNN, the atoms of any bound ligands, so that Eq. (3) becomes *p*_*θ*_(*x* | *S*) = Π_*t*_ *p*_*θ*_(*x*_*π*(*t*)_ | *x*_*π*(*<t*)_, *S*). Unlike many autoregressive models, which decode in a fixed order, these models are trained with randomly permuted decoding orders, so that *π* is drawn uniformly at random, independently for each particle to introduce an additional source of stochasticity between particles in the decoding process.

#### 4.1.6 Reward calibration

The above description assumes that the target tilted distribution *p*_*λ*_(*x*) ∝ *p*_*θ*_(*x*) exp(*λ r*(*x*)) is known, but in practice, this is usually not the case. Instead, the task is to sample protein sequences with a given property, for which the reward function is rather a proxy, and the tilt strength *λ*, which can be absorbed in a reward scaling, is a hyperparameter that needs to be tuned. Importantly, the optimal choice of *λ* can depend not only on the design task *r*(*x*), but may also differ for different target folds *S*. To make *λ* more transferable among different tasks and targets, we scale the reward by a factor that may depend on the target protein structure *S* and the design task,

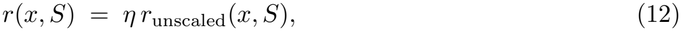

and choose *η* ∈ R^+^ based on the typical spread of the reward, for example as the inverse of its standard deviation over a set of calibration sequences C [63],

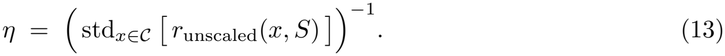

To obtain the set of calibration samples *C*, we either perform a short unsteered calibration run on the target structure before steering, or use an individual reward scale *η* for each population and choose *C* as the set of particles at the first resampling step of that population, for which the reward values are available for free. In the latter case, we use the unscaled reward to select the top *k* designs from a steered run, eliminating a potential per-population bias that may be introduced by using a population-dependent scaling factor *η*.

#### 4.1.7 Compute-matched baseline

To separate the contribution of the steering from that of the additional reward evaluations it spends, we compare every steered run against oversampling the corresponding unsteered model as a compute-matched baseline. Generating *K* final sequences with FK steering requires a factor of *R* more reward evaluations than generating the same number of sequences with the base model. To match the number of reward evaluations and inverse folding model rollouts, we sample *R* times more sequences from the unsteered base model, a total of *R* × *K* sequences, and select the top *K* sequences according to the reward function. We refer to those top *K* sequences as the *best-of-N* baseline.

### 4.2 Reward functions and task-specific settings

In this section, we report the task-specific scores and evaluation settings for the different experiments. The hyperparameters for Feynman–Kac steering such as steering strength *λ*, number of particles, number of resampling checkpoints, choice of potential, lookahead temperature, and decoding temperature are reported in Table 1.

#### 4.2.1 Solubility

We define a reward function for solubility guidance that is composed of refoldability, represented via the self-consistency RMSD (scRMSD) of the refolded structure predicted by Chai-1 in single sequence mode [33], and three terms incentivizing high solubility. First, the negative fraction *f*_ap_ of apolar residues on the surface, which acts as a proxy for solubility [32], second, the fraction *f*_c_ of surface residues carrying a full charge, and third, the negative mean net charge on the surface 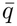. The two latter are motivated from the observation that charged residues on the surface have been shown to correlate with solubility, especially for negative charge [34, 35]. The net charge is calculated from the Henderson–Hasselbalch equation at pH 7.4, using side-chain p*K*_a_ values Lys 10.8, Arg 12.5, His 6.5, Asp 3.9, Glu 4.1, Cys 8.5 and Tyr 10.1. Each term is thresholded, such that it only contributes if it is above or below a certain bound, yielding the reward function

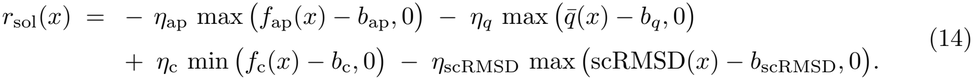

The per-term thresholds are set to *b*_ap_ = 0.2, *b*_*q*_ = −0.1, *b*_c_ = 0.5 and *b*_scRMSD_ = 2 Å, and the importance weights *η* are calibrated per target and per term, by dividing through the standard deviation across a set of calibration samples, such that each term has a similar impact on the overall reward.

We observed empirically that the scRMSD term of the reward is below its threshold of 2 Å for much of the decoding process, and hence only turn it on for the last 5 of the *R* = 20 resampling steps to reduce computational cost. Since the folding model evaluations dominate inference time substantially – a reward call including the structure prediction takes about 800 times longer than a full decoding rollout and solubility evaluation – compute is matched by matching folding model evaluations, hence the best-of-*N* baseline samples 5 times more sequences than the steered run.

#### 4.2.2 Immunogenicity

We evaluate the immunogenicity of a designed sequence *x* by the predicted number of peptides presented on MHC class I and class II molecules across panels of HLA alleles. To favor sequences with fewer presented peptides, we define the reward as

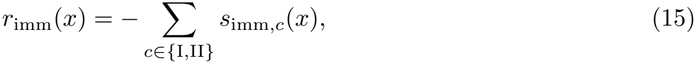

where *s*_imm,*c*_(*x*) denotes the predicted number of presented peptides across the allele panel of MHC class *c*. Details of the scoring functions and allele selection are provided in Section A2.

#### 4.2.3 Thermostability

We evaluate sequence thermostability using TemStaPro [40], which is trained to estimate whether a sequence exhibits thermophilic characteristics. Using TemStaPro facilitates a comparison with HyperMPNN [23], an inverse-folding model based on ProteinMPNN retrained on hyperthermophilic proteomes. TemStaPro processes the mean-pooled ProtT5-XL [64] embedding e(*x*) through an ensemble of *S* = 5 feedforward neural networks per temperature threshold *T*. Since classification logits offer a more sensitive scale than the respective converted probabilities for extreme values, we define the thermostability reward as the mean pre-sigmoid logit *z*_*T,s*_ across the 60, 65, and 70 °C classification heads,

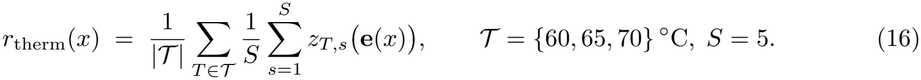

##### Melting temperature window steering

To steer sequence design on the Top7 backbone (PDB ID 1QYS) [65] towards a target melting temperature of *T*_target_ = 42.5 °C (corresponding to a 40–45 °C window), we define the reward as the negative mean absolute deviation between predicted melting temperatures and *T*_target_ across the two protein melting point prediction models DeepSTABp [66] and TemBERTure [67]:

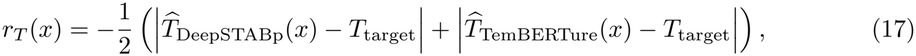

where 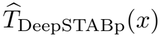 is evaluated in lysate mode at a growth temperature of 37 °C and 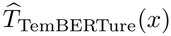 is averaged across its three model replicas. Prior to steering, raw rewards are normalized by the empirical standard deviation estimated from 64 unsteered ProteinMPNN draws.

#### 4.2.4 Multi-objective steering

To optimize thermostability and immunogenicity jointly, we balance the thermostability reward against the combined immunogenicity reward by weighting the normalized *r*_therm_ with a factor of 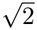 relative to each normalized MHC class term, so that both objectives contribute about equally to reward variance,

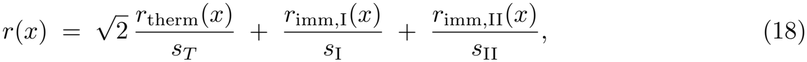

where *s*_*T*_, *s*_I_, and *s*_II_ are the standard deviations of the individual terms across ProteinMPNN samples. We then standardize the composite reward following the strategy from Section 4.1.6.

#### 4.2.5 Contrastive ligand binding

We aim to design a sequence *x* that is predicted to bind a cognate ligand and not a decoy ligand, using two independent Chai-1 [33] predictions in single sequence mode, one for each ligand. The reward combines the interface confidence of the two complexes with two terms restricting the cognate prediction to the target binding pocket:

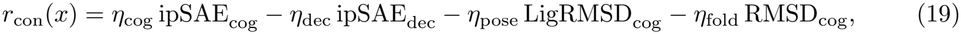

where ipSAE is an interface confidence score calculated from the predicted aligned error matrix [48], LigRMSD denotes the ligand RMSD of the refolded structure to the target pose, and RMSD denotes the C_*α*_ RMSD of the cognate prediction to the target backbone. We use *η*_cog_ = 12, *η*_dec_ = 8, *η*_pose_ = 0.5, and *η*_fold_ = 0.2 for all runs. Reference structures, ligand definitions, and prediction settings are given in Section A6.

#### 4.2.6 Multistate sequence design

We aim to design a single sequence *x* compatible with two experimentally observed conformations, *S*_*A*_ and *S*_*B*_. Sequences are generated with TiedMPNN [50], which averages decoding logits across the two backbones. We evaluate each sequence using AlphaFold2 initial guess (AFIG) [55], initialized separately from each target conformation without an MSA. The reward combines structural agreement with both states and prediction confidence:

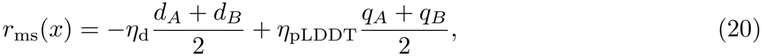

where *d*_*s*_ is the C_*α*_ RMSD to the corresponding target state after rigid superposition, and *q*_*s*_ is the mean pLDDT scaled to [0, 1]. We use *η*_d_ = 1 and *η*_pLDDT_ = 5 for all targets. This evaluates structural self-consistency with each state rather than their relative populations or interconversion.

#### 4.2.7 Ligand-induced switching

We aim to design a sequence *x* predicted to adopt the apo conformation *S*_apo_ without a ligand and the holo conformation *S*_holo_ with the ligand present. We predict both conditions using Chai-1 [33] and combine structural agreement with the target states, prediction confidence, and recovery of the crystallographic ligand pose:

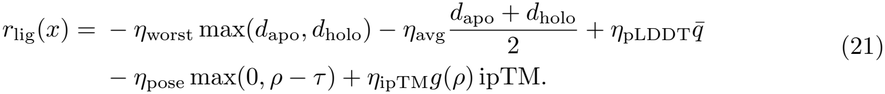

Here, *d*_apo_ and *d*_holo_ are the C_*α*_ RMSDs to the corresponding target conformations, and 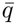 is the mean pLDDT across the two conditions. For the holo prediction, *ρ* is the ligand heavy-atom RMSD to the crystal pose after protein C_*α*_ alignment, and ipTM is the protein–ligand ipTM. The pose penalty increases linearly above *τ*, while the gate

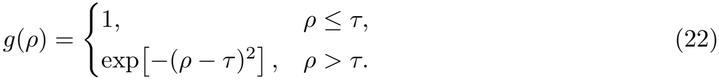

progressively downweights the ipTM reward when the ligand deviates from the target pose. We set *τ* = 2 Å and use the following weights for all targets:

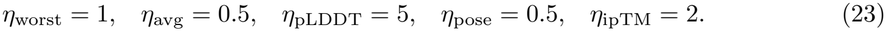

Before steering, we divide the reward by a per-target calibration factor estimated from unsteered sequences (Section 4.1.6). We find that averaging metrics over 3 independent seeds makes the guidance with the composite reward defined above more stable.

### 4.3 Related work

#### Inference-time guidance of protein sequence models

Classifier guidance [27] is an established steering method for continuous diffusion or flow-based models that relies on adding the gradients of a noise-aware classifier for the desired property to the predicted denoising steps. Nisonoff *et al*. [25] propose Discrete Guidance, extending classifier guidance to discrete diffusion formulated as continuous-time Markov chains. ProteinGuide [20] builds on this to condition masked diffusion and autoregressive models like ProteinMPNN on properties such as stability or enzymatic activity. Both models require dedicated noise-aware classifier models for each property, which excludes the rewards based on full-sequence property predictors and co-folding models used in our work and makes them not directly comparable to the presented method that accepts established property predictors in a plug-and-play fashion.

#### Sequential Monte Carlo steering of generative models

Sequential Monte Carlo has been used to sample conditional distributions with continuous diffusion models, for instance by twisting protein backbone denoising trajectories for motif scaffolding [68], before Singhal *et al*. [28] formally introduced Feynman–Kac steering of continuous diffusion models, allowing arbitrary rewards to tilt the distribution. For proteins, Hartman *et al*. [63] steered the continuous backbone structure generation model RFdiffusion with rewards based on interface binding energy and secondary structure.

#### Multistate and ligand-responsive design

Beyond the sequence generation methods TiedMPNN [50] and DynamicMPNN [24] covered in Section 2.4, structure co-generation models have also been proposed for multistate design. ProDiT [53] generates *de novo* backbone structures and corresponding sequences with a multimodal diffusion model conditioned on multiple states, and SwitchCraft [52] generates structure-sequence pairs by backpropagating through the structure prediction model Boltz-1 [69] to optimize for versatile structure-based objectives such as conformational switching or motif disruption upon binding.

## Code availability

We provide a python package for Feynman–Kac steering of inverse folding models on GitHub at https://github.com/graeter-group/fk-mpnn, including config files for all experiments from this paper, and an interface for implementing custom reward functions.

## Data availability

We provide the target backbones for all design tasks reported in this work as benchmark datasets at https://github.com/graeter-group/fk-mpnn.

## Acknowledgements

This project has received funding from the European Research Council (ERC) under the European Union’s Horizon 2020 research and innovation programme (grant agreement No. 101002812). We acknowledge project support from the Max Planck Computing and Data Facility and the Max Planck School Matter to Life supported by the Dieter Schwarz Foundation and the German Federal Ministry of Education and Research (BMBF) in collaboration with the Max Planck Society. This work was also supported by Vetenskapsrådet (2021-03979) and the Knut and Alice Wallenberg Foundation (2022-0032). Computational resources were provided by Berzelius through NAISS and KAW (2021-29 and 2026-197).

## Extended Data

### A1 Further details on the multistate design benchmark

In this experiment, each target consists of two experimentally resolved conformational states (e.g. for KaiB and Mad2 as in Figure 4), and we aim to design a *de novo* sequence compatible with both. We follow the test set of DynamicMPNN [24], which comprises 96 structural pairs composed of hinge, metamorphic, and transporter proteins. We subset the dataset for proteins up to 400 residues in size, which defines our final evaluation set of 77 structural pairs reported in the main text and Figure 4.

To evaluate whether a designed sequence encodes the desired multistate behavior, we subject it to refolding with the AlphaFold2 initial guess (AFIG) pipeline, as in DynamicMPNN. The AFIG pipeline folds the sequence in single sequence mode (without MSA), while supplying the target backbone as an identity masked template and as the initial coordinates for recycling. The predicted confidence and especially the structural deviation (RMSD) from the target state of the predicted model then serve as an estimate of sequence-structure compatibility, as demonstrated by Roney & Ovchinnikov [54] and adopted as an *in silico* filter for *de novo* design [55, 59].

In our case, for every target structural state (referred to as A and B in Figure 4) we run an independent forward pass with AFIG (monomer weights `model_1_ptm`, 3 recycles, no relaxation, seed 0), with the designed sequence being the query. For each forward pass we compute the C_*α*_ RMSD between the prediction and the experimental structure of the template state, and the mean predicted pLDDT over the residues. We consider a designed sequence to encode desired multistate behavior if RMSDs to both states are ≤ 2 Å and pLDDT ≥ 0.8. Native sequences are scored with the identical protocol and are reported as a reference.

To additionally test whether AFIG simply reproduces the supplied structural templates, we evaluated the top 20 FK-steered sequences using two unrelated structures as decoy states A and B, with the same prediction and scoring settings. Predictions showed high RMSDs to the decoy structures and low pLDDT, supporting the interpretation that structural agreement with the target states reflects sequence–structure compatibility rather than indiscriminate reproduction of the input states (Table A1), consistent with observations made by Roney & Ovchinnikov [54]. To further demonstrate the contribution of conditioning sequence design on both conformations, we generated 100 sequences with ProteinMPNN from state A alone and 100 from state B, evaluating each sequence against both states. These single-state designs showed poorer predicted compatibility with the two target conformations than multistate designs, particularly for pairs separated by at least 4 Å (Table A1).

**Table A1.**
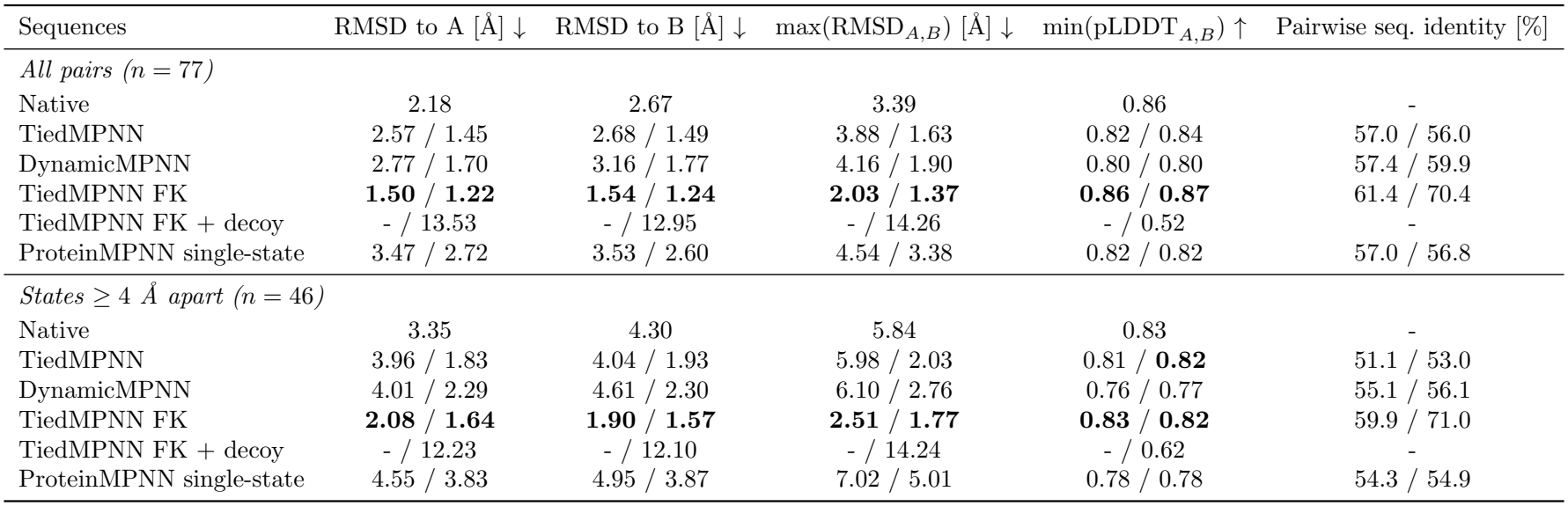
AFIG evaluation of sequence compatibility with both target conformations for multistate design. Values report the median across structural pairs over all sampled sequences / mean over the top 20 ranked sequences. We report the diversity of the sampled sequences as the mean pairwise identity among the designed sequences of a pair (median over pairs). Native sequences are evaluated using the same protocol. For the decoy control, the top 20 FK-steered sequences are evaluated using two unrelated structures in place of target states A and B, with RMSDs measured relative to the corresponding decoys. For the single-state ProteinMPNN control, we sampled 100 sequences from state A and 100 from state B alone and evaluated against both states; values are averaged over the two starting states.

| Sequences | RMSD to A [Å] ↓ | RMSD to B [Å] ↓ | max(RMSD<sub>*A*,*B*</sub>) [Å] ↓ | min(pLDDT<sub>*A*,*B*</sub>) ↑ | Pairwise seq. identity [%] |
|---|---|---|---|---|---|
| *All pairs (n* = 77*)* |  |  |  |  |  |
| Native | 2.18 | 2.67 | 3.39 | 0.86 | - |
| TiedMPNN | 2.57 / 1.45 | 2.68 / 1.49 | 3.88 / 1.63 | 0.82 / 0.84 | 57.0 / 56.0 |
| DynamicMPNN | 2.77 / 1.70 | 3.16 / 1.77 | 4.16 / 1.90 | 0.80 / 0.80 | 57.4 / 59.9 |
| TiedMPNN FK | **1.50** / **1.22** | **1.54** / **1.24** | **2.03** / **1.37** | **0.86** / **0.87** | 61.4 / 70.4 |
| TiedMPNN FK + decoy | - / 13.53 | - / 12.95 | - / 14.26 | - / 0.52 | - |
| ProteinMPNN single-state | 3.47 / 2.72 | 3.53 / 2.60 | 4.54 / 3.38 | 0.82 / 0.82 | 57.0 / 56.8 |
| *States* ≥ 4 *Å apart (n* = 46*)* |  |  |  |  |  |
| Native | 3.35 | 4.30 | 5.84 | 0.83 | - |
| TiedMPNN | 3.96 / 1.83 | 4.04 / 1.93 | 5.98 / 2.03 | 0.81 / **0.82** | 51.1 / 53.0 |
| DynamicMPNN | 4.01 / 2.29 | 4.61 / 2.30 | 6.10 / 2.76 | 0.76 / 0.77 | 55.1 / 56.1 |
| TiedMPNN FK | **2.08** / **1.64** | **1.90** / **1.57** | **2.51** / **1.77** | **0.83** / **0.82** | 59.9 / 71.0 |
| TiedMPNN FK + decoy | - / 12.23 | - / 12.10 | - / 14.24 | - / 0.62 | - |
| ProteinMPNN single-state | 4.55 / 3.83 | 4.95 / 3.87 | 7.02 / 5.01 | 0.78 / 0.78 | 54.3 / 54.9 |

### A2 Further details on immunogenicity scoring

We assess the immunogenicity of a sequence *x* of length *L* by its predicted presentation on MHC class I and MHC class II molecules across panels of human leukocyte antigen (HLA) alleles. Because MHC presentation operates on short peptides, we decompose *x* into all overlapping *k*-mers of length *k* ∈ {8, 9, 10} for class I and *k* = 15 for class II, scoring them with NetMHCpan-4.2 [38] and NetMHCIIpan-4.3 [39], respectively. For every *k*-mer *x*_*i*:*i*+*k*−1_ and allele *a*, each predictor outputs a %rank score representing the percentile of the predicted eluted-ligand score relative to typical natural peptides. Lower %rank values indicate higher binding likelihood and are therefore unfavorable for non-immunogenic design. Following Halbwedl *et al*. [37], we define the class-specific reward *r*_imm,*c*_(*x*) for *c* ∈ {I, II} as the negative count of presented peptides across the allele panel

*A*_*c*_ using the standard weak-binder threshold of %rank ≤ 2, yielding

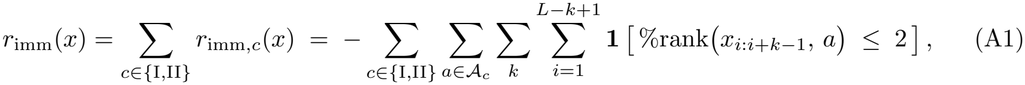

where *k* ∈ {8, 9, 10} for *c* = I and *k* = 15 for *c* = II. Peptides presented on multiple alleles are counted once per allele, and all sequence windows, including fixed positions, contribute to the sum. Following CAPE [36] and DeImmu-MPNN [37], the class I panel comprises six HLA-A, HLA-B, and HLA-C alleles (A*02:01, A*24:02, B*07:02, B*39:01, C*07:01, and C*16:01), and the class II panel comprises six HLA-DRB1 alleles (01:01, 03:01, 04:01, 07:01, 11:01, and 15:01).

During steering, we replace NetMHCpan-4.2 and NetMHCIIpan-4.3 in Eq. (A1) with efficient position-weight-matrix (PWM) surrogates constructed following Gasser *et al*. [36] and Halbwedl *et al*. [37]. For each allele *a* and peptide length *k*, we score 10^6^ random peptides with the corresponding neural network predictor and retain the subset *P*_*a,k*_ satisfying %rank ≤ 2. From *P*_*a,k*_, we compute the position weight matrix *W*_*a,k*_ and peptide score *s*_*a,k*_(*y*) for any *k*-mer *y* as

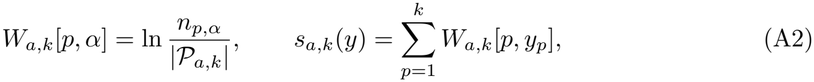

where *n*_*p,α*_ denotes the count of amino acid *α* at position *p* within P_*a,k*_. A peptide is classified as presented if *s*_*a,k*_(*y*) *> c*_*a,k*_. For class I, *c*_*a,k*_ is calibrated to match the positive prediction rate of NetMHCpan on typical natural peptides [36], whereas for class II, *c*_*a,k*_ is set to the 98th percentile of PWM scores across random 15-mers [37].

### A3 Further details on ligand-induced fold switching

#### A3.1 Dataset filtering details

We constructed the benchmark from the ligand-induced subset of the dataset introduced in the ProMiSE paper [56], which contains 350 apo/holo crystal structure pairs grouped into 87 distinct sequence clusters. We retained one representative pair per cluster and filtered for proteins of at most 300 residues with apo and holo states separated by at least 3 Å C_*α*_ RMSD. For each pair, sequences were first aligned to create a residue mapping in case of differing sequences, followed by structural alignment of the corresponding residues. We then predicted the apo and holo complexes of the native sequence and retained proteins whose predicted ligand poses in the holo configuration had ligand atom RMSDs below 2 Å relative to the crystal structures after protein C_*α*_ alignment. This retained in total 5 structural pairs, whose results we report in the main text.

#### A3.2 Evaluation of ligand-induced conformational switching with BioEmu2

In addition to ligand-induced state switching evaluation with Chai-1 reported in Figure 5, we sampled conformational ensembles with BioEmu2 [58] in the presence and absence of the ligand for all five targets. Concretely, we generated 1,000 states with a lag time of 1 *µ*s, started from the Chai-1 predicted structure of the design with the ligand present (holo+ligand) or ligand removed (holo-ligand). Starting both simulations from the same holo conformation provides a test of whether ligand removal alone shifts the population of states towards the apo state, as desired. Each of the sampled conformations is scored against the two reference states, *A* (holo) and *B* (apo), with the fraction of native contacts:

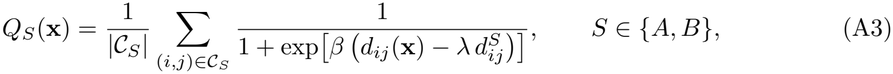

computed on the C_*α*_ atoms, with hyperparameters *β* = 5 Å^−1^ and *λ* = 1.2, following Lewis *et al*. [70]. The contact set *C*_*S*_ contains the C_*α*_ pairs with sequence separation |*i* − *j*| ≥ 4 and 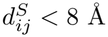 in reference state *S* that are state-specific,

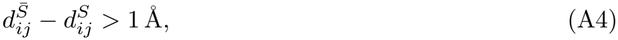

where 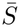 is the other state. Hence *Q*_*A*_ counts only contacts specific to the holo state and *Q*_*B*_ only those specific to the apo state. We consider a sample to be in the apo state if *Q*_*B*_ *> Q*_*A*_. The apo-like fraction of a design we report in Figure A1 is

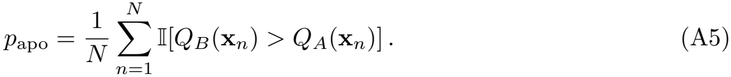

with *N* the number of samples. We report the distribution of *p*_apo_ over the top 10 designs for FK, best-of-*N*, and negative controls predicted by Chai-1 to remain holo-like in the absence of ligand, with the wild type as reference.

### A4 Unsteered oversampling at ten times more compute

To test whether the advantage of FK steering can be recovered by sampling unsteered models at much larger compute budgets, we repeated the multi-objective experiment of Section 2.2 with a tenfold larger unsteered budget, drawing 200,000 sequences per backbone and base model and retaining the best 1,000, compared to the 1,000 FK designs from Section 2.2 that require only 20,000 reward evaluations. In Figure A2a, we show the results of this experiment, demonstrating that the gap between FK steering and unsteered oversampling remains substantial across all five backbones and three base models. The reason for the saturation of oversampling unsteered models becomes particularly visible when comparing the probability densities of the two objectives for the best 1,000 of 200,000 unsteered draws with that of the FK-steered distribution (Figure A2b,c): the tail of the unsteered distribution shows a steep decline in density towards extreme values of either objective, whereas FK steering lifts the density at these extreme modes and shifts the onset of the tail’s decline (Figure A2b,c).

### A5 Tuning the melting temperature of Top7

To demonstrate continuous property tuning towards an arbitrary intermediate regime, we steer the hyperthermostable *de novo* protein Top7 [65] towards a target melting window of 40–45 °C (centered at *T*_m_ = 42.5 °C). This setting exemplifies a design task where retraining a specialized inverse-folding model is impractical due to limited training data in narrow temperature windows, and where unsteered oversampling fails to reach the desired regime. We combine two melting point predictors built on distinct protein language model backbones, namely DeepSTABp [66] (based on

ProtT5-XL [64] embeddings) and TemBERTure [67] (based on ProtBERT [64] embeddings). Under an equal budget of reward evaluations, FK-ProteinMPNN shifts the predicted melting temperature distribution substantially closer to the target window than compute-matched best-of-*N* oversampling across both predictors (Figure A3a,b). Specifically, FK-ProteinMPNN reduces the median predicted *T*_m_ from ~68 °C to ~44 °C on DeepSTABp, landing directly within the 40–45 °C target band, and from ~58 °C to ~46 °C on TemBERTure, closely approaching the upper boundary of the target window. Crucially, reducing thermal stability does not compromise foldability, as FK-ProteinMPNN designs maintain a median scRMSD of ~ 0.9 Å matching native Top7 and achieve higher predicted confidence (pLDDT *>* 0.91) than both best-of-*N* oversampling and the native sequence (Figure A3c–f).

### A6 Contrastive ligand binding on RamR

As a target backbone structure we use chain A of the berberine-bound wild-type RamR [71] (PDB 3VW2), restricted to the 184 modeled residues 8–191. Since no crystal structure of wild-type RamR with any of the three target alkaloids is available, the reference ligand poses entering LigandMPNN and LigRMSD_cog_ in Eq. (19) are templated Chai-1 predictions of the wild type with the respective ligand, inserted in the aligned target protein backbone. Papaverine and noscapine are passed to the structure predictor via their chemical component identifiers EV1 and 08N, whereas tetrahydropapaverine has no such entry and is passed as a SMILES string. All structure predictions of designed candidates are performed using Chai-1 [33] without a template and without an MSA, with 3 recycles and 200 diffusion sampling steps.

### A7 Ablations

To evaluate sensitivity to FK steering hyperparameters and select an efficient rollout strategy, we performed an ablation on the TemStaPro thermostability design task (Section 4.2.3) across five representative backbones (`3ECA`, `2ST1`, `1BTL`, `1CEX`, and `1AU1`; Table A3), as the reward computation in this particular case is cheap. Starting from the base configuration (*R*=20 resampling steps, guidance strength *λ*=8, greedy lookahead *τ*_look_=0 with *K*=1 sample, and *P* =20 particles per population), we systematically varied each parameter while holding the remaining settings fixed. Increasing the number of resampling steps (*R*) or particles (*P*) alone improves thermostability gains up to *R* = 20 and *P* = 20, beyond which returns diminish relative to the increase in required reward evaluations per population (*P* × *R* × *K*). Higher guidance strength (*λ*) monotonically increases target scores without additional reward evaluations, though overly large values can tilt the distribution towards extreme regions. Introducing stochasticity into single-sample lookahead rollouts (*K*=1, *τ*_look_ *>* 0) consistently degrades performance relative to greedy argmax lookahead (*τ*_look_ = 0). Furthermore, comparing greedy single-sample lookahead (*K*=1, *τ*_look_=0) against multi-sample stochastic lookahead (*K*=10, *τ*_look_=0.3) shows that *K*=1 greedy lookahead matches the performance of multi-sample rollouts at a 10× lower rollout evaluation cost, motivating its use across all experiments.

**Table A3.** Hyperparameter analysis for FK steering of ProteinMPNN on the TemStaPro thermostability reward. We compare relative to the base configuration (*R*=20 resampling steps, guidance strength *λ*=8, greedy lookahead *τ*_look_=0 with *K*=1 sample, and *P* =20 particles per population), with the base value marked by an asterisk (^∗^). For *K*=10, completions are sampled at *τ*_look_=0.3 and particles are weighted by the mean reward across the 10 completions. Gain in *T* reports the median TemStaPro pre-activation logit (Section 4.2.3) over all delivered designs minus the median of 20,000 unsteered ProteinMPNN draws per backbone, summarized as mean ± s.e.m. across five backbones (`3ECA`, `2ST1`, `1BTL`, `1CEX`, and `1AU1`; 10 populations each). Reward evaluations per population equals *P* × *R* × *K*. Bold values indicate the highest gain within each scanned parameter.

| Scanned parameter | Value | Gain in *T* ↑ | Reward evaluations per pop. |
|---|---|---|---|
| Resampling steps (*R*) | 2 | +2.07 ± 0.18 | 40 |
|  | 10 | +4.97 ± 0.67 | 200 |
|  | 20<sup>*</sup> | +5.70 ± 0.72 | 400 |
|  | 100 | **+5.92 ± 0.74** | 2,000 |
| Guidance strength (*λ*) | 1 | +1.56 ± 0.20 | 400 |
|  | 2 | +2.71 ± 0.36 | 400 |
|  | 8<sup>*</sup> | +5.70 ± 0.72 | 400 |
|  | 16 | +6.51 ± 0.67 | 400 |
|  | 32 | **+7.09 ± 0.60** | 400 |
| Lookahead temperature (*τ*<sub>look</sub>) | 0<sup>*</sup> | **+5.70 ± 0.72** | 400 |
|  | 0.1 | +5.44 ± 0.64 | 400 |
|  | 0.3 | +4.86 ± 0.49 | 400 |
|  | 0.5 | +4.61 ± 0.47 | 400 |
| Lookahead samples (*K*) | (*K* = 1, *τ*<sub>look</sub> = 0)<sup>\*</sup> | **+5.70 ± 0.72** | 400 |
|  | (*K* = 1, *τ*<sub>look</sub> = 0.3) | +4.86 ± 0.49 | 400 |
|  | (*K* = 10, *τ*<sub>look</sub> = 0.3) | +5.68 ± 0.65 | 4,000 |
| Particles (*P*) | 2 | +2.22 ± 0.22 | 40 |
|  | 5 | +4.46 ± 0.58 | 100 |
|  | 10 | +5.04 ± 0.72 | 200 |
|  | 20<sup>*</sup> | +5.70 ± 0.72 | 400 |
|  | 50 | +5.79 ± 0.73 | 1,000 |
|  | 100 | **+5.79 ± 0.74** | 2,000 |

### A8 Full benchmark for thermostability, immunogenicity, multi-objective steering, and solubility

To benchmark Feynman–Kac steering for thermostability and immunogenicity, we curated a structural dataset combining a total of 26 validation backbones of CAPE-MPNN [36] and DeImmu-MPNN [37] and 23 additional enzymes and proteins that possess experimentally solved crystal structures in the RCSB Protein Data Bank. We preprocessed each structure to retain only chain A and removed all heteroatoms and water molecules. Next, we predicted the structures of both the native sequence and an unconstrained ProteinMPNN design for every backbone, retaining only targets where both sequences refold within a scRMSD of 2 Å, using Chai-1, relative to the experimental crystal structure. After this filtering, we retain 6 backbones of the CAPE-MPNN and DeImmu-MPNN datasets and 16 of the additional 23 backbones.

The performance of FK-steered models and respective base models on the full benchmark is reported in Table A4 and Figure A4 for thermostability, in Table A5 and Figure A5 for immunogenicity, and in Table A6 and Figure A6 for joint optimization of thermostability and immunogenicity. For target 1AU1 we observe a higher than usual increase in scRMSD upon steering of DeImmu-MPNN, for other targets and design settings, scRMSD is largely unaffected or improves by steering.

**Fig. A5.**
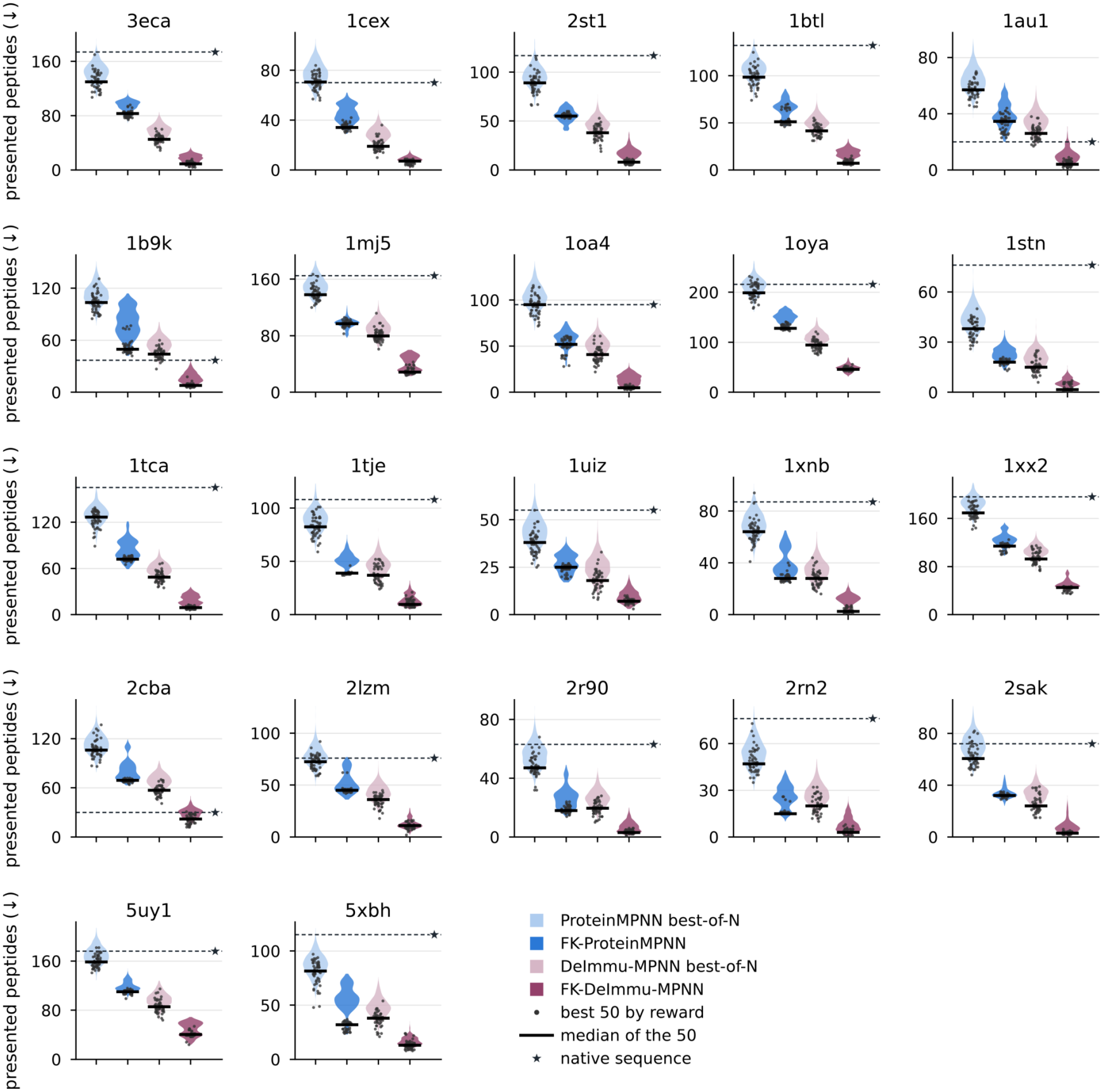
Deimmunization steering across all 22 benchmark backbones. Total predicted MHC-I and MHC-II presented peptides (↓, scored by NetMHCpan-4.2 and NetMHCIIpan-4.3) for sequences generated across all 22 test backbones (labeled by PDB ID) by compute-matched best-of-*N* ProteinMPNN, FK-steered ProteinMPNN, best-of-*N* DeImmu-MPNN, and FK-steered DeImmu-MPNN. Violin distributions span all generated sequences per method, black points indicate the top 50 designs ranked by the PWM immunogenicity reward, and horizontal black bars denote medians of the top 50 designs.

**Fig. A6.**
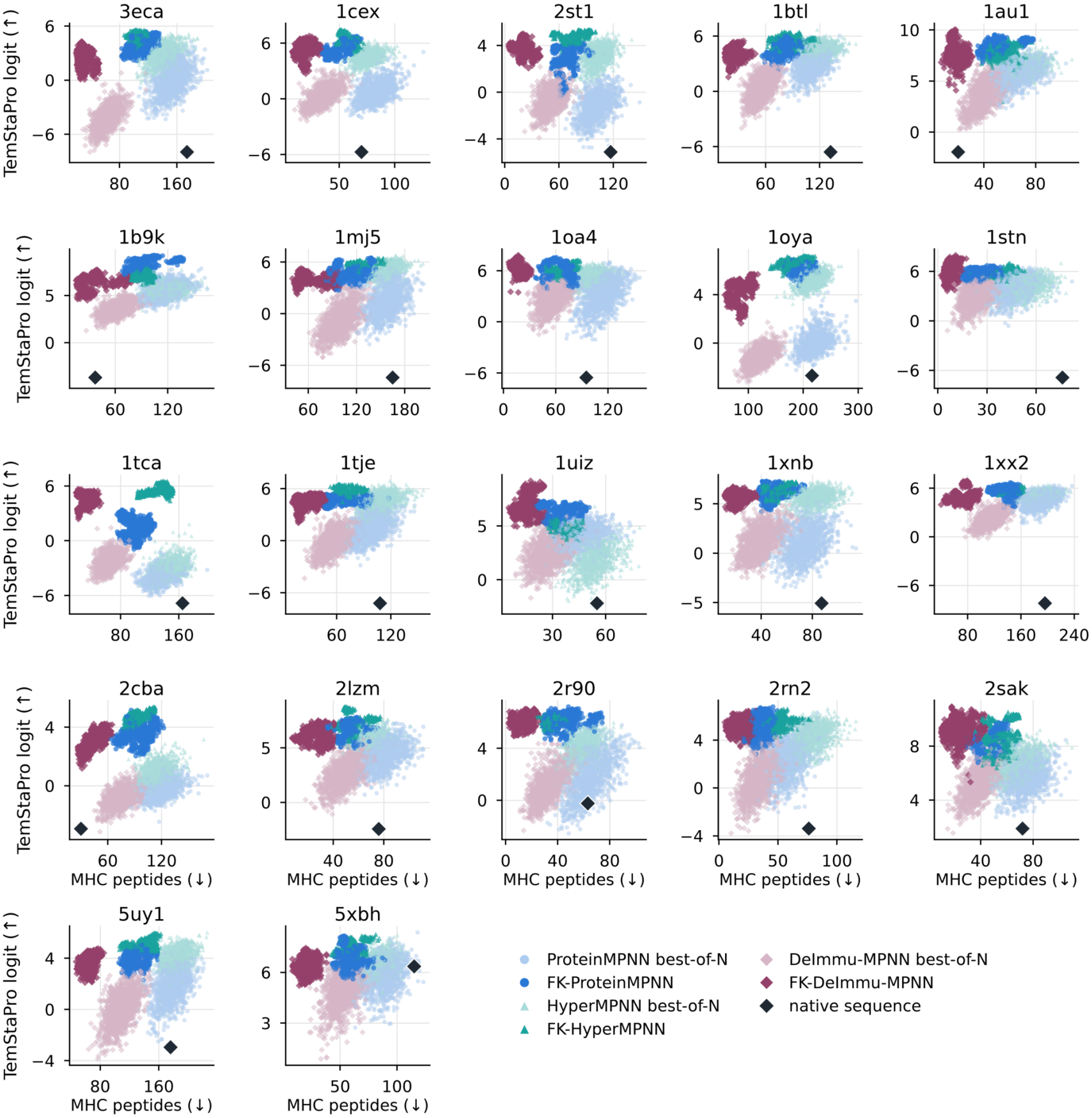
Joint distributions of total predicted MHC-I and MHC-II presented peptides (↓, horizontal axis) and mean TemStaPro pre-activation thermostability logit (↑, vertical axis) across all 22 test backbones labeled by PDB ID. Designs are generated under a matched evaluation budget (1,000 FK-steered sequences versus 20,000 unsteered best-of-*N* draws) using ProteinMPNN (light blue for best-of-*N* and dark blue for FK-steered), HyperMPNN (light teal for best-of-*N* and dark teal for FK-steered), and DeImmu-MPNN (light burgundy for best-of-*N* and dark burgundy for FK-steered).

**Fig. A7.**
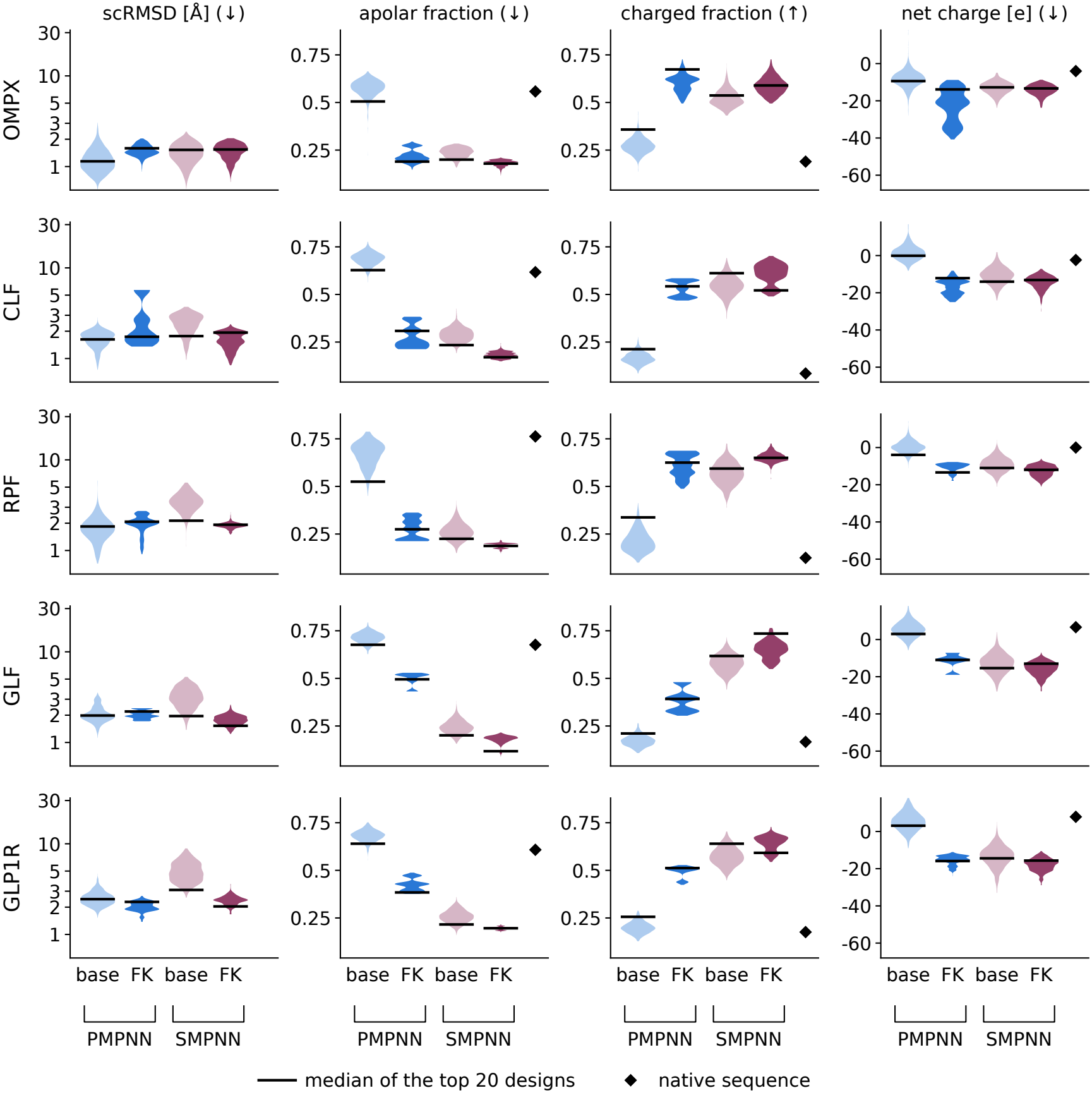
Solubility steering for the individual target folds from Figure 2. Distributions over the 1,000 designs of the FK-steered and top 1,000 designs of the unsteered models ProteinMPNN and SolubleMPNN for the four terms of the solubility reward (Eq. (14)). Pale colors denote the compute-matched best-of-*N* baselines and saturated colors the FK-steered models. Black bars are the medians of the top 20 ranked designs of each arm, and black diamonds the native sequence.

**Table A4.** Thermostability design performance for the targets shown in Figure 2 and pooled over all 22 evaluated targets (see Section A8). *T* : TemStaPro mean logit score. Values are medians over all designed sequences / over the top 50 sequences. scRMSD and pLDDT are only reported for the top 50 sequences. Bold: best arm per target and column. Native identity / similarity: median over all designed sequences of the fraction of positions identical to / with a positive BLOSUM62 score against the native sequence. Rows: the five main-text backbones and, in the last block, the median performance across all 22 backbones.

| Method | *T* (TemStaPro) ↑ | scRMSD [Å] ↓ | pLDDT ↑ | Native identity | Native similarity |
|---|---|---|---|---|---|
| *Target 3ECA (L-asparaginase II)* |  |  |  |  |  |
| Native | – | 0.69 | 0.93 | 1.00 | 1.00 |
| ProteinMPNN BoN | 0.90 / 2.72 | 1.03 | **0.90** | 0.51 | 0.67 |
| ProteinMPNN FK | **4.36** / **5.10** | **0.82** | **0.90** | 0.51 | 0.67 |
| HyperMPNN BoN | 4.15 / 4.82 | 1.14 | 0.88 | 0.53 | 0.68 |
| *Target 1CEX (cutinase)* |  |  |  |  |  |
| Native | – | 0.44 | 0.95 | 1.00 | 1.00 |
| ProteinMPNN BoN | 1.40 / 2.58 | 1.17 | **0.90** | 0.51 | 0.62 |
| ProteinMPNN FK | **5.01** / **6.22** | **1.04** | 0.89 | 0.50 | 0.61 |
| HyperMPNN BoN | 4.94 / 5.56 | 2.25 | 0.82 | 0.50 | 0.63 |
| *Target 2ST1 (subtilisin BPN’)* |  |  |  |  |  |
| Native | – | 0.35 | 0.97 | 1.00 | 1.00 |
| ProteinMPNN BoN | −0.56 / 0.38 | **0.61** | **0.95** | 0.56 | 0.71 |
| ProteinMPNN FK | 2.50 / 3.95 | 0.67 | **0.95** | 0.56 | 0.71 |
| HyperMPNN BoN | **3.79** / **4.39** | 0.72 | 0.93 | 0.57 | 0.71 |
| *Target 1BTL (TEM-1 beta-lactamase)* |  |  |  |  |  |
| Native | – | 0.61 | 0.95 | 1.00 | 1.00 |
| ProteinMPNN BoN | 4.02 / 4.92 | 0.99 | **0.91** | 0.45 | 0.65 |
| ProteinMPNN FK | 4.91 / **5.98** | **0.94** | **0.91** | 0.45 | 0.65 |
| HyperMPNN BoN | **5.41** / 5.81 | 1.27 | 0.88 | 0.46 | 0.66 |
| *Target 1AU1 (interferon-beta)* |  |  |  |  |  |
| Native | – | 1.66 | 0.84 | 1.00 | 1.00 |
| ProteinMPNN BoN | 6.69 / 7.53 | **1.90** | **0.82** | 0.26 | 0.50 |
| ProteinMPNN FK | **7.92** / **9.38** | 2.85 | 0.77 | 0.26 | 0.50 |
| HyperMPNN BoN | 7.21 / 7.71 | 1.96 | **0.82** | 0.28 | 0.51 |
| *Median over all 22 backbones* |  |  |  |  |  |
| Native | – | 0.62 | 0.94 | 1.00 | 1.00 |
| ProteinMPNN BoN | 3.14 / 4.48 | 1.01 | **0.90** | 0.50 | 0.66 |
| ProteinMPNN FK | **5.54** / **6.61** | **0.97** | **0.90** | 0.50 | 0.66 |
| HyperMPNN BoN | **5.54** / 6.07 | 1.20 | 0.89 | 0.47 | 0.66 |

**Table A5.** Immunogenicity design performance for the targets shown in Figure 2 and pooled over all 22 evaluated targets (see Section A8). MHC-I / MHC-II / MHC-I+II: number of presented peptides per design (NetMHCpan-4.2 / NetMHCIIpan-4.3 / sum). Values are medians over all designed sequences / over the top 50 sequences. scRMSD and pLDDT are only reported for the top 50 sequences. Bold: best arm per target and column. Native identity / similarity: median over all designed sequences of the fraction of positions identical to / with a positive BLOSUM62 score against the native sequence.

| Method | MHC-I ↓ | MHC-II ↓ | MHC-I+II ↓ | scRMSD [Å] ↓ | pLDDT ↑ | Native identity | Native similarity |
|---|---|---|---|---|---|---|---|
| *Target 3ECA (L-asparaginase II)* |  |  |  |  |  |  |  |
| Native | – | – | – | 0.69 | 0.93 | 1.00 | 1.00 |
| ProteinMPNN BoN | 94.0 / 88.0 | 50.5 / 43.0 | 144.0 / 130.0 | 0.94 | **0.91** | 0.51 | 0.66 |
| ProteinMPNN FK | 62.0 / 59.0 | 30.0 / 22.5 | 95.0 / 83.0 | **0.88** | 0.90 | 0.51 | 0.65 |
| DeImmu-MPNN BoN | 43.0 / 33.0 | 14.0 / 12.0 | 57.5 / 45.0 | 1.05 | 0.89 | 0.44 | 0.60 |
| DeImmu-MPNN FK | **13.0** / **8.0** | **3.0** / **0.5** | **17.0** / **9.0** | 0.96 | 0.89 | 0.41 | 0.56 |
| *Target 1CEX (cutinase)* |  |  |  |  |  |  |  |
| Native | – | – | – | 0.44 | 0.95 | 1.00 | 1.00 |
| ProteinMPNN BoN | 56.0 / 52.5 | 20.0 / 18.0 | 77.0 / 70.5 | 0.95 | 0.90 | 0.51 | 0.63 |
| ProteinMPNN FK | 34.0 / 26.0 | 10.0 / 8.0 | 45.0 / 34.0 | **0.76** | **0.91** | 0.49 | 0.62 |
| DeImmu-MPNN BoN | 24.0 / 17.0 | 4.0 / 2.0 | 28.0 / 19.0 | 1.27 | 0.88 | 0.43 | 0.56 |
| DeImmu-MPNN FK | **8.0** / **6.0** | **0.0** / **0.0** | **8.0** / **7.0** | 1.35 | 0.86 | 0.41 | 0.53 |
| *Target 2ST1 (subtilisin BPN’)* |  |  |  |  |  |  |  |
| Native | – | – | – | 0.35 | 0.97 | 1.00 | 1.00 |
| ProteinMPNN BoN | 71.0 / 65.5 | 24.0 / 21.0 | 96.0 / 89.0 | 0.59 | **0.95** | 0.55 | 0.71 |
| ProteinMPNN FK | 43.0 / 39.0 | 12.0 / 16.0 | 56.0 / 55.0 | **0.49** | **0.95** | 0.53 | 0.68 |
| DeImmu-MPNN BoN | 38.0 / 30.5 | 8.0 / 7.0 | 47.0 / 38.0 | 0.61 | 0.94 | 0.49 | 0.64 |
| DeImmu-MPNN FK | **14.0** / **5.0** | **2.0** / **2.5** | **17.0** / **8.0** | 1.00 | 0.90 | 0.46 | 0.61 |
| *Target 1BTL (TEM-1 beta-lactamase)* |  |  |  |  |  |  |  |
| Native | – | – | – | 0.61 | 0.95 | 1.00 | 1.00 |
| ProteinMPNN BoN | 81.0 / 75.5 | 26.0 / 22.5 | 107.0 / 98.5 | **0.85** | **0.92** | 0.44 | 0.63 |
| ProteinMPNN FK | 52.0 / 43.0 | 13.0 / 8.0 | 66.0 / 51.0 | 0.90 | 0.91 | 0.43 | 0.63 |
| DeImmu-MPNN BoN | 40.0 / 33.0 | 9.0 / 8.0 | 50.0 / 41.5 | 0.92 | 0.90 | 0.39 | 0.59 |
| DeImmu-MPNN FK | **15.0** / **8.0** | **2.0** / **0.0** | **17.0** / **8.0** | 1.10 | 0.90 | 0.37 | 0.56 |
| *Target 1AU1 (interferon-beta)* |  |  |  |  |  |  |  |
| Native | – | – | – | 1.66 | 0.84 | 1.00 | 1.00 |
| ProteinMPNN BoN | 49.0 / 45.0 | 15.0 / 12.0 | 64.0 / 57.0 | 1.73 | 0.83 | 0.26 | 0.49 |
| ProteinMPNN FK | 28.0 / 27.0 | 11.0 / 5.5 | 38.0 / 34.5 | **1.46** | **0.85** | 0.27 | 0.50 |
| DeImmu-MPNN BoN | 28.0 / 22.0 | 6.0 / 3.0 | 35.0 / 26.0 | 1.96 | 0.82 | 0.24 | 0.47 |
| DeImmu-MPNN FK | **8.0** / **3.0** | **1.0** / **0.0** | **9.0** / **3.0** | 2.40 | 0.78 | 0.23 | 0.45 |
| *Median over all 22 backbones* |  |  |  |  |  |  |  |
| Native | – | – | – | 0.62 | 0.94 | 1.00 | 1.00 |
| ProteinMPNN BoN | 61.0 / 55.0 | 29.0 / 27.5 | 92.5 / 85.8 | **0.94** | **0.91** | 0.50 | 0.66 |
| ProteinMPNN FK | 39.0 / 29.0 | 15.0 / 12.0 | 56.0 / 47.2 | 0.99 | **0.91** | 0.49 | 0.65 |
| DeImmu-MPNN BoN | 35.0 / 28.8 | 11.0 / 7.8 | 47.0 / 38.0 | 1.16 | 0.89 | 0.44 | 0.62 |
| DeImmu-MPNN FK | **11.5** / **6.0** | **3.0** / **0.8** | **15.0** / **8.0** | 1.35 | 0.88 | 0.41 | 0.58 |

**Table A6.** Combined thermostability and immunogenicity design performance for the targets shown in Figure 2 and pooled over all 22 evaluated targets (see Section A8). *T* : TemStaPro mean logit score. MHC-I+II: number of presented peptides per design (NetMHCpan-4.2 + NetMHCIIpan-4.3, summed). Values are medians over all designed sequences / over the top 50 sequences. scRMSD and pLDDT are only reported for the top 50 sequences. Bold: best arm per target and column (native excluded). Native identity / similarity: median over all designed sequences of the fraction of positions identical to / with a positive BLOSUM62 score against the native sequence.

| Method | *T* (TemStaPro) ↑ | MHC-I+II ↓ | scRMSD [Å] ↓ | pLDDT ↑ | Native identity | Native similarity |
|---|---|---|---|---|---|---|
| *Target 3ECA (L-asparaginase II)* |  |  |  |  |  |  |
| Native | – | – | 0.69 | 0.93 | 1.00 | 1.00 |
| ProteinMPNN BoN | 0.05 / 1.79 | 154.0 / 148.5 | 1.02 | **0.90** | 0.51 | 0.66 |
| ProteinMPNN FK | 3.75 / 3.21 | 112.0 / 97.5 | 1.06 | 0.89 | 0.50 | 0.66 |
| HyperMPNN BoN | 3.10 / 3.51 | 140.0 / 134.5 | 1.23 | 0.88 | 0.53 | 0.68 |
| HyperMPNN FK | **4.75** / **4.99** | 109.0 / 95.0 | 1.06 | 0.88 | 0.52 | 0.68 |
| DeImmu-MPNN BoN | −4.23 / −3.71 | 62.0 / 56.0 | 1.02 | 0.89 | 0.45 | 0.60 |
| DeImmu-MPNN FK | 2.49 / 4.03 | **29.0** / **27.0** | **0.93** | 0.88 | 0.44 | 0.59 |
| *Target 1CEX (cutinase)* |  |  |  |  |  |  |
| Native | – | – | 0.44 | 0.95 | 1.00 | 1.00 |
| ProteinMPNN BoN | 0.78 / 2.19 | 82.0 / 79.5 | 0.92 | **0.91** | 0.51 | 0.63 |
| ProteinMPNN FK | 5.39 / 5.38 | 55.0 / 41.0 | **0.80** | **0.91** | 0.48 | 0.60 |
| HyperMPNN BoN | 4.58 / 5.00 | 75.0 / 71.0 | 1.86 | 0.83 | 0.50 | 0.64 |
| HyperMPNN FK | **6.07** / **7.19** | 58.0 / 52.0 | 1.64 | 0.84 | 0.48 | 0.62 |
| DeImmu-MPNN BoN | 0.20 / 1.42 | 34.0 / 33.5 | 1.24 | 0.89 | 0.44 | 0.57 |
| DeImmu-MPNN FK | 5.43 / 6.32 | **17.0** / **15.0** | 1.40 | 0.87 | 0.42 | 0.54 |
| *Target 2ST1 (subtilisin BPN’)* |  |  |  |  |  |  |
| Native | – | – | 0.35 | 0.97 | 1.00 | 1.00 |
| ProteinMPNN BoN | −1.18 / −0.10 | 101.0 / 94.0 | 0.61 | **0.95** | 0.56 | 0.71 |
| ProteinMPNN FK | 2.99 / 3.50 | 68.0 / 69.0 | 0.63 | **0.95** | 0.55 | 0.69 |
| HyperMPNN BoN | 3.18 / 3.68 | 103.0 / 97.5 | 0.79 | 0.93 | 0.57 | 0.71 |
| HyperMPNN FK | **4.76** / **5.05** | 75.0 / 54.0 | 0.77 | 0.92 | 0.55 | 0.69 |
| DeImmu-MPNN BoN | −0.70 / −0.06 | 50.0 / 43.0 | 0.65 | 0.94 | 0.49 | 0.65 |
| DeImmu-MPNN FK | 3.73 / 4.06 | **21.0** / **9.0** | **0.57** | 0.94 | 0.47 | 0.61 |
| *Target 1BTL (TEM-1 beta-lactamase)* |  |  |  |  |  |  |
| Native | – | – | 0.61 | 0.95 | 1.00 | 1.00 |
| ProteinMPNN BoN | 3.01 / 3.88 | 111.0 / 104.5 | 0.84 | **0.92** | 0.44 | 0.64 |
| ProteinMPNN FK | 4.73 / 4.09 | 82.0 / 67.5 | **0.73** | 0.91 | 0.44 | 0.64 |
| HyperMPNN BoN | 4.67 / 4.76 | 120.0 / 113.5 | 1.18 | 0.88 | 0.46 | 0.66 |
| HyperMPNN FK | **5.36** / **5.64** | 85.0 / 70.0 | 1.03 | 0.88 | 0.45 | 0.65 |
| DeImmu-MPNN BoN | 0.33 / 1.35 | 54.0 / 50.0 | 0.94 | 0.90 | 0.40 | 0.60 |
| DeImmu-MPNN FK | 4.17 / 5.04 | **25.0** / **25.0** | 0.90 | **0.92** | 0.37 | 0.59 |
| *Target 1AU1 (interferon-beta)* |  |  |  |  |  |  |
| Native | – | – | 1.66 | 0.84 | 1.00 | 1.00 |
| ProteinMPNN BoN | 5.95 / 6.33 | 68.0 / 62.5 | 1.88 | **0.82** | 0.26 | 0.50 |
| ProteinMPNN FK | **8.36** / 8.92 | 46.0 / 47.0 | 1.68 | **0.82** | 0.28 | 0.51 |
| HyperMPNN BoN | 6.57 / 6.92 | 72.0 / 65.0 | 1.76 | **0.82** | 0.28 | 0.52 |
| HyperMPNN FK | 7.67 / 7.83 | 56.0 / 43.0 | **1.44** | 0.80 | 0.28 | 0.51 |
| DeImmu-MPNN BoN | 4.01 / 5.29 | 42.0 / 39.0 | 2.35 | 0.80 | 0.25 | 0.48 |
| DeImmu-MPNN FK | 7.60 / **9.49** | **19.0** / **15.5** | 3.38 | 0.68 | 0.25 | 0.48 |
| *Median over all 22 backbones* |  |  |  |  |  |  |
| Native | – | – | 0.62 | 0.94 | 1.00 | 1.00 |
| ProteinMPNN BoN | 2.10 / 3.31 | 99.0 / 92.2 | **1.01** | **0.91** | 0.50 | 0.66 |
| ProteinMPNN FK | 5.82 / 6.11 | 70.0 / 52.5 | 1.15 | 0.90 | 0.48 | 0.65 |
| HyperMPNN BoN | 4.70 / 4.99 | 101.5 / 94.0 | 1.16 | 0.89 | 0.48 | 0.66 |
| HyperMPNN FK | **5.88** / 6.05 | 68.5 / 59.5 | 1.24 | 0.88 | 0.47 | 0.65 |
| DeImmu-MPNN BoN | 0.80 / 2.17 | 53.0 / 43.8 | 1.17 | 0.89 | 0.45 | 0.62 |
| DeImmu-MPNN FK | 5.36 / **6.27** | **24.5** / **19.0** | 1.53 | 0.88 | 0.43 | 0.60 |

For solubility, we selected five target folds: the claudin-like (CLF), rhomboid protease (RPF) and GPCR-like (GLF) folds from Goverde *et al*. [22], representing proteins involved in tight-junction formation, intramembrane proteolysis and receptor signaling, respectively, together with the bacterial outer membrane protein OmpX, implicated in adhesion, and the glucagon-like peptide-1 receptor (GLP1R), which regulates glucose-dependent insulin secretion. We report the performance of the FK-steered models and the respective baselines on the five solubility targets including the fraction of charged surface residues and the net charge on the surface in Table A7 and Figure A7. The effect of FK is consistent: for the majority of targets and base models, FK steering lowers the exposed apolar fraction, raises the fraction of charged surface residues, and shifts the surface net charge towards negative values, while scRMSD is either retained below 2 Å or improved.

**Table A7.** Solubility design performance per target. Values are medians over all designed sequences / over the top 20 sequences for each target. Surface net charge: Henderson–Hasselbalch charge at pH 7.4 summed over the solvent-exposed positions; surface charged fraction: the fraction of those positions carrying a full charge (Section 4.2.1). Pairwise identity: average sequence identity between any two generated designs for that target.

| Method | Apolar surface fraction ↓ | Surface net charge [*e*] ↓ | Surface charged fraction ↑ | scRMSD [Å] ↓ | pLDDT ↑ | Pairwise identity ↓ |
|---|---|---|---|---|---|---|
| *Target OMPX* |  |  |  |  |  |  |
| Native | 0.558 | −4.0 | 0.189 | – | – | – |
| ProteinMPNN BoN | 0.579 / 0.505 | −8.0 / −9.4 | 0.274 / 0.358 | 1.13 / 1.14 | 0.887 / 0.877 | 0.45 / 0.43 |
| FK-ProteinMPNN | 0.211 / 0.189 | −21.0 / −13.9 | 0.611 / 0.674 | 1.47 / 1.59 | 0.836 / 0.816 | 0.54 / 0.80 |
| SolubleMPNN BoN | 0.242 / 0.200 | −12.9 / −12.8 | 0.516 / 0.537 | 1.40 / 1.53 | 0.874 / 0.878 | 0.44 / 0.44 |
| FK-SolubleMPNN | 0.189 / 0.179 | −13.9 / −13.3 | 0.589 / 0.589 | 1.51 / 1.54 | 0.877 / 0.881 | 0.52 / 0.59 |
| *Target CLF* |  |  |  |  |  |  |
| Native | 0.617 | −2.4 | 0.085 | – | – | – |
| ProteinMPNN BoN | 0.691 / 0.628 | +1.0 / −0.1 | 0.160 / 0.213 | 1.69 / 1.63 | 0.850 / 0.849 | 0.49 / 0.47 |
| FK-ProteinMPNN | 0.255 / 0.309 | −17.1 / −12.1 | 0.532 / 0.543 | 1.81 / 1.74 | 0.769 / 0.840 | 0.70 / 0.74 |
| SolubleMPNN BoN | 0.287 / 0.234 | −11.0 / −14.0 | 0.543 / 0.612 | 2.50 / 1.77 | 0.767 / 0.798 | 0.51 / 0.54 |
| FK-SolubleMPNN | 0.181 / 0.170 | −14.0 / −13.1 | 0.617 / 0.521 | 1.58 / 1.93 | 0.793 / 0.750 | 0.63 / 0.85 |
| *Target RPF* |  |  |  |  |  |  |
| Native | 0.762 | 0.0 | 0.125 | – | – | – |
| ProteinMPNN BoN | 0.675 / 0.525 | +0.1 / −3.9 | 0.200 / 0.338 | 1.73 / 1.84 | 0.853 / 0.848 | 0.49 / 0.49 |
| FK-ProteinMPNN | 0.275 / 0.275 | −9.8 / −13.4 | 0.613 / 0.625 | 2.00 / 2.08 | 0.742 / 0.724 | 0.76 / 0.77 |
| SolubleMPNN BoN | 0.263 / 0.225 | −9.0 / −11.0 | 0.562 / 0.594 | 3.41 / 2.13 | 0.726 / 0.751 | 0.49 / 0.51 |
| FK-SolubleMPNN | 0.188 / 0.188 | −12.0 / −12.0 | 0.650 / 0.650 | 1.89 / 1.92 | 0.783 / 0.814 | 0.64 / 0.91 |
| *Target GLF* |  |  |  |  |  |  |
| Native | 0.676 | +6.6 | 0.167 | – | – | – |
| ProteinMPNN BoN | 0.716 / 0.676 | +5.1 / +3.0 | 0.167 / 0.211 | 1.96 / 1.98 | 0.837 / 0.833 | 0.41 / 0.40 |
| FK-ProteinMPNN | 0.520 / 0.495 | −11.0 / −11.0 | 0.392 / 0.392 | 1.96 / 2.20 | 0.850 / 0.857 | 0.62 / 0.65 |
| SolubleMPNN BoN | 0.245 / 0.201 | −12.9 / −15.4 | 0.578 / 0.618 | 3.11 / 1.96 | 0.730 / 0.759 | 0.43 / 0.45 |
| FK-SolubleMPNN | 0.186 / 0.118 | −15.0 / −13.0 | 0.657 / 0.735 | 1.77 / 1.53 | 0.792 / 0.793 | 0.57 / 0.75 |
| *Target GLP1R* |  |  |  |  |  |  |
| Native | 0.608 | +7.9 | 0.176 | – | – | – |
| ProteinMPNN BoN | 0.680 / 0.640 | +5.2 / +3.1 | 0.200 / 0.256 | 2.44 / 2.45 | 0.792 / 0.794 | 0.39 / 0.39 |
| FK-ProteinMPNN | 0.424 / 0.384 | −14.9 / −15.9 | 0.504 / 0.512 | 2.02 / 2.28 | 0.788 / 0.755 | 0.60 / 0.70 |
| SolubleMPNN BoN | 0.256 / 0.216 | −13.0 / −14.4 | 0.576 / 0.640 | 4.81 / 3.09 | 0.641 / 0.716 | 0.38 / 0.39 |
| FK-SolubleMPNN | 0.200 / 0.196 | −17.5 / −15.7 | 0.648 / 0.592 | 2.37 / 2.04 | 0.769 / 0.782 | 0.56 / 0.72 |

### A9 Independent predictors for thermostability and immunogenicity

For thermostability and immunogenicity, alternative established predictors exist. We hence test the sequences designed in Section 2.2 on these additional predictors that were not used for steering and report the results in Figures A8–A10. The highlighted top-50 subsets in each evaluation remain ranked by their original scores assigned by the predictors used for steering.

For thermostability, we score the designs with ProLaTherm [72], a thermophilicity classifier trained on a distinct dataset and objective from TemStaPro. We report the unbounded logit difference *z*_1_ − *z*_0_ (higher values indicate greater thermophilicity) to avoid softmax saturation. As for the original TemStaPro predictor (Figure A4), FK-steered ProteinMPNN substantially elevates ProLaTherm logits over unsteered ProteinMPNN best-of-*N* and native sequences across all 22 backbones, exceeding the specialized HyperMPNN baseline on most targets (Figure A8).

**Fig. A8.**
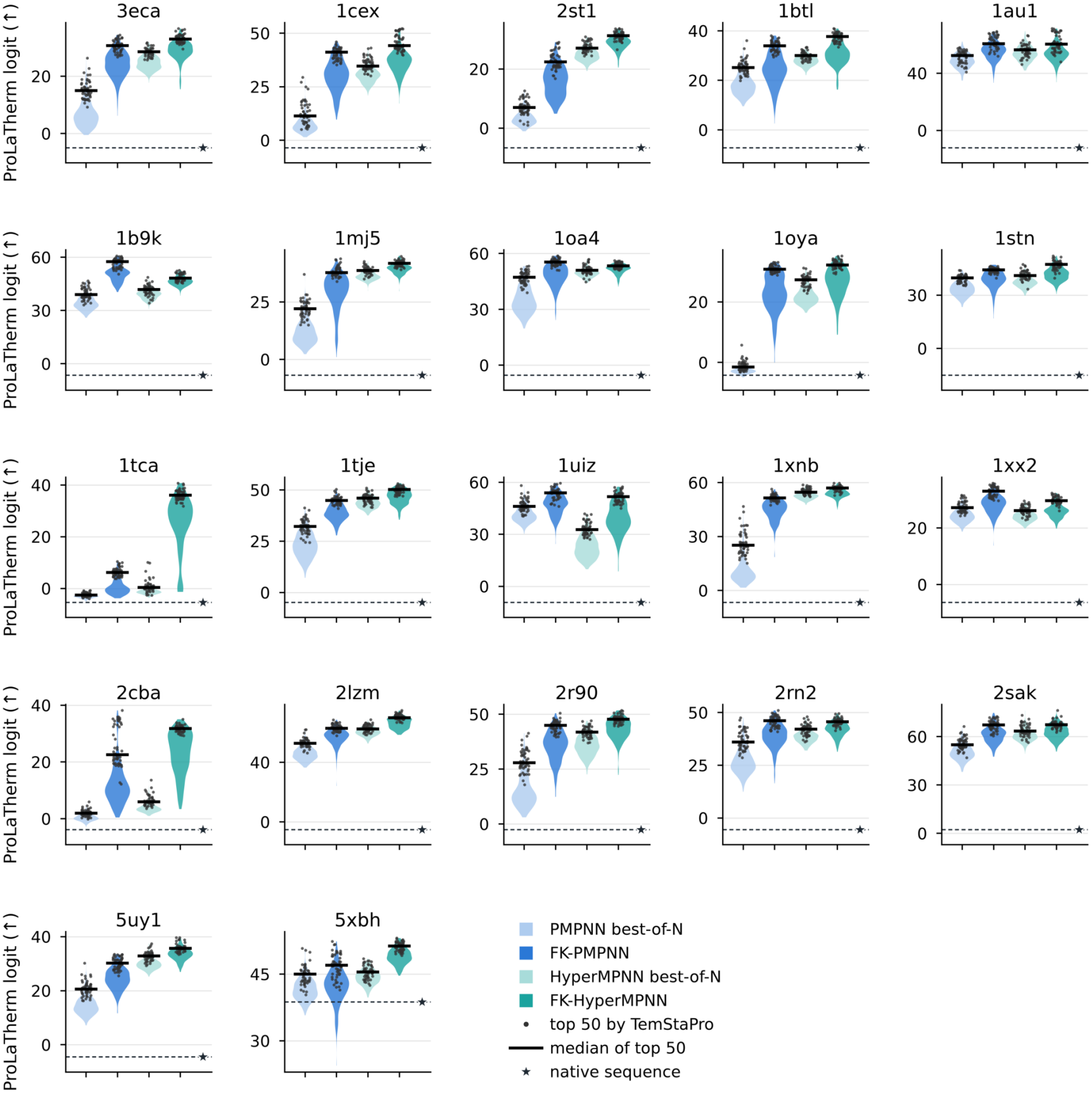
Thermostability evaluation using the alternative predictor ProLaTherm. We report ProLaTherm logit difference (*z*_1_ − *z*_0_, ↑) across the compute-matched best-of-*N* ProteinMPNN, FK-steered ProteinMPNN, best-of-*N* HyperMPNN, and FK-steered HyperMPNN. Violins show the distribution over all generated sequences, black points mark the top 50 designs selected by their TemStaPro logit score, horizontal black bars denote the median of those 50 designs, and dashed horizontal lines with stars indicate the native sequence.

For immunogenicity, where the steering relies on position-weight matrix (PWM) surrogates fitted to NetMHCpan and NetMHCIIpan, we evaluate designs with MixMHCpred-3.0 [73] (all 8–10-mers after removing human self-peptides, counting distinct peptides with %Rank ≤2 across the six steered MHC-I alleles: `HLA-A*02:01`, `A*24:02`, `B*07:02`, `B*39:01`, `C*07:01`, and `C*16:01`) and MixMHC2pred [74] (all 15-mers without context across the six steered DRB1 alleles: `DRB1*01:01`, `03:01`, `04:01`, `07:01`, `11:01`, and `15:01`, summing presented windows with %Rank ≤2 per allele). Total presented peptides predicted by MixMHCpred exhibit the same systematic reductions across all 22 backbones as the original predictors NetMHCpan and NetMHCIIpan, with FK-steered DeImmu-MPNN achieving the lowest epitope burden on every target (Figure A9).

**Fig. A9.**
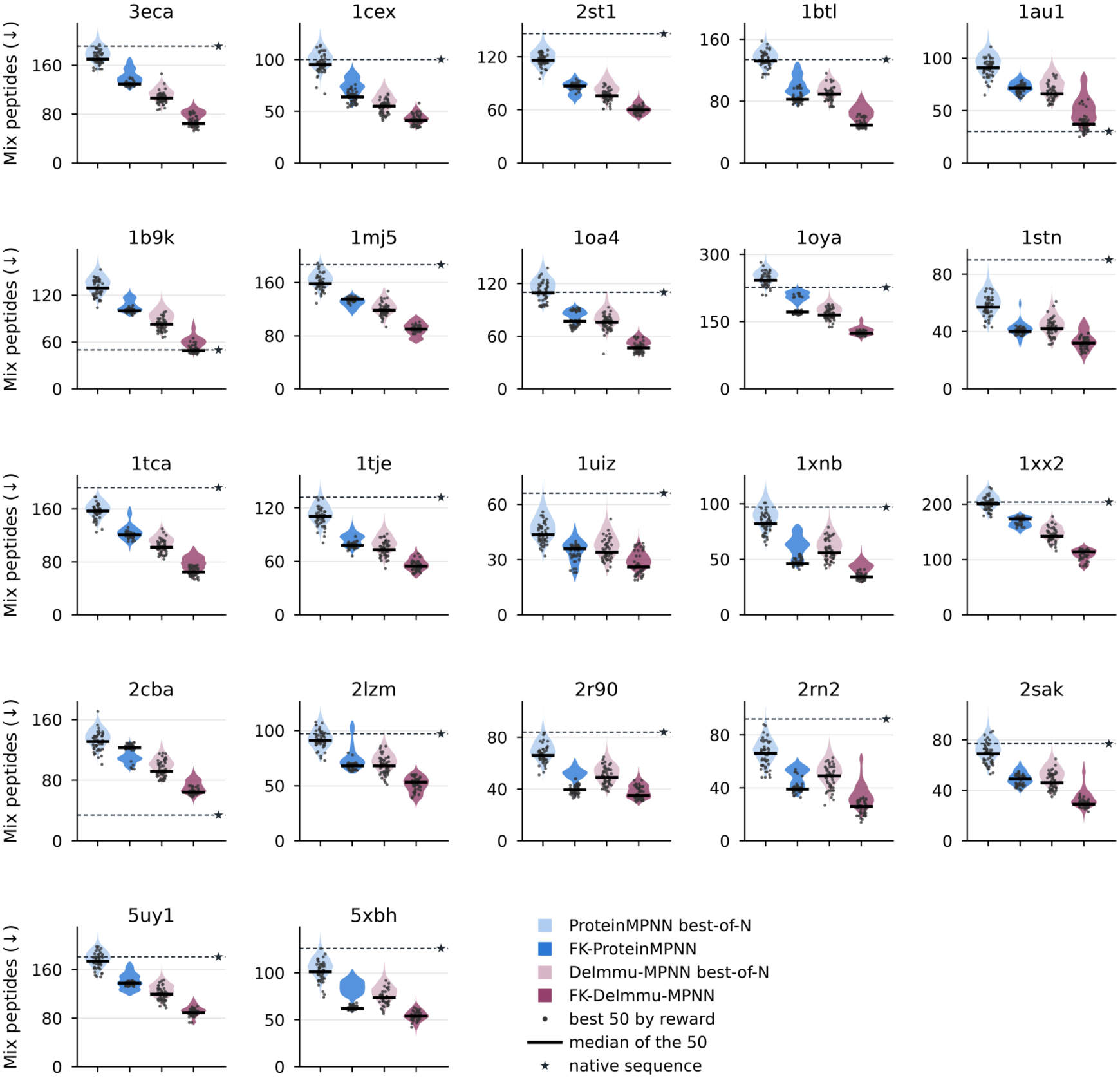
Immunogenicity evaluation using the alternative predictors MixMHCpred and MixMHC2pred. We report total predicted presented peptides across the compute-matched best-of-*N* ProteinMPNN, FK-steered ProteinMPNN, best-of-*N* DeImmu-MPNN, and FK-steered DeImmu-MPNN. Violins show the distribution over all generated sequences, black points mark the top 50 designs selected by their PWM immunogenicity reward used for steering, horizontal black bars denote the median of those 50 designs, and dashed horizontal lines with stars indicate the native sequence.

Finally, for joint multi-objective steering, held-out ProLaTherm and MixMHC evaluations reproduce the substantial distribution shifts observed with the predictors used for steering (Figure A10), confirming that steering does not overfit the respective surrogate prediction model.

**Fig. A10.**
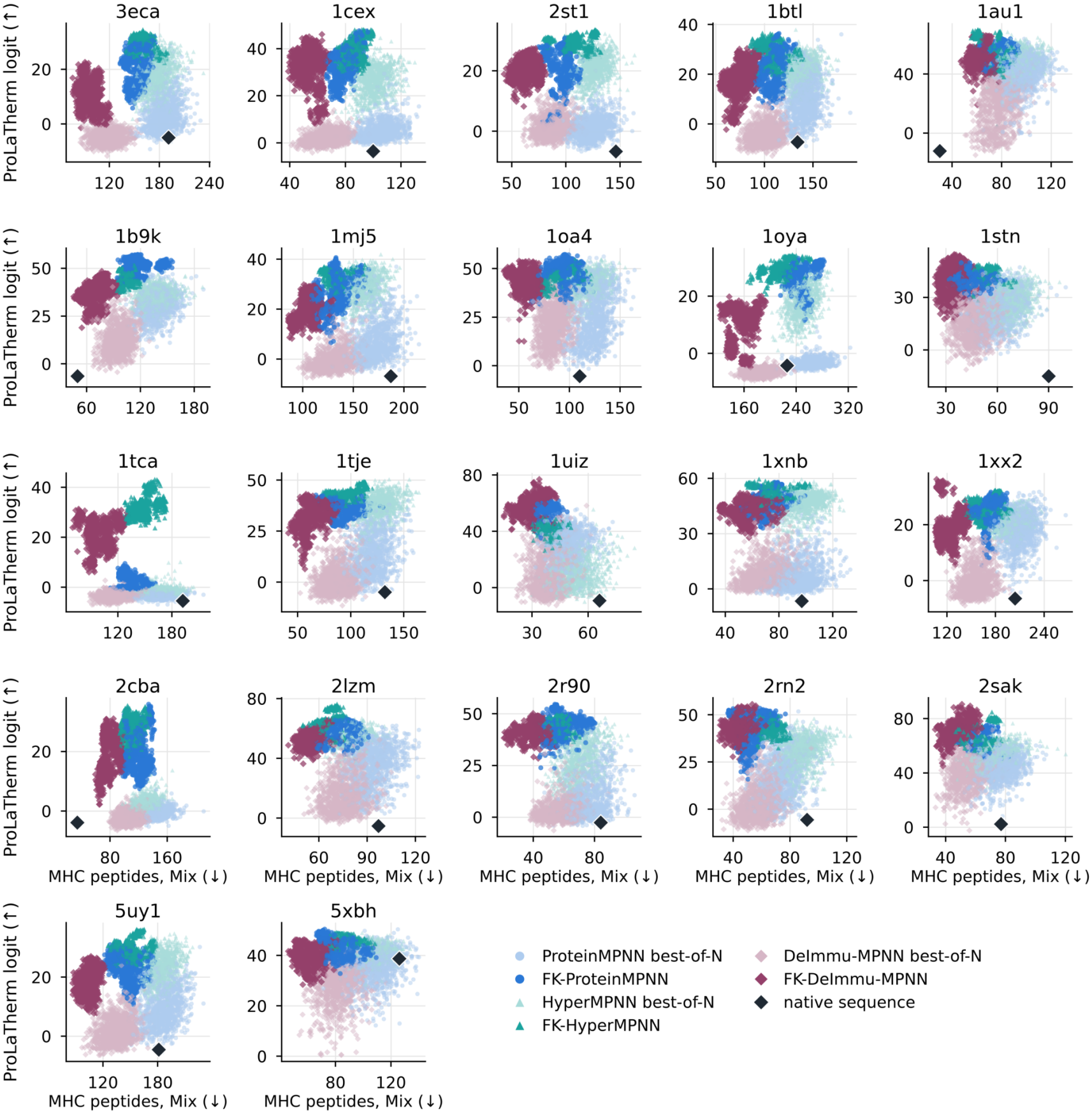
Joint thermostability and immunogenicity evaluation using the alternative predictors ProLaTherm, MixMHCpred, and MixMHC2pred. We report immunogenicity as total predicted presented peptides (↓, horizontal axis) versus thermostability measured by ProLaTherm logit difference (*z*_1_ − *z*_0_, ↑, vertical axis) across the compute-matched best-of-*N* and FK-steered variants of ProteinMPNN (light blue and dark blue), HyperMPNN (light teal and dark teal), and DeImmu-MPNN (light burgundy and dark burgundy), with the best-of-*N* color listed first. Each point shows a single generated sequence, and black diamonds indicate the native sequence.

### A10 Steering for MHC class I presentation

We select DeImmu-MPNN as the specialized immunogenicity baseline since it addresses both MHC classes I and II simultaneously. Focusing solely on MHC class I, we evaluate both CAPE-MPNN [36] and DeImmu-MPNN [37] across all 22 target backbones. Evaluated on MHC class I presentation alone, best-of-*N* oversampling of CAPE-MPNN achieves substantially greater epitope depletion than both unconstrained ProteinMPNN and MHC-I-steered FK-ProteinMPNN across all 22 targets (Figure A11). However, this selection degrades structural fidelity, pushing median scRMSD values above the 2 Å designability threshold on 9 of 22 targets, compared with 3 of 22 targets for FK-ProteinMPNN (Figure A12).

**Fig. A11.**
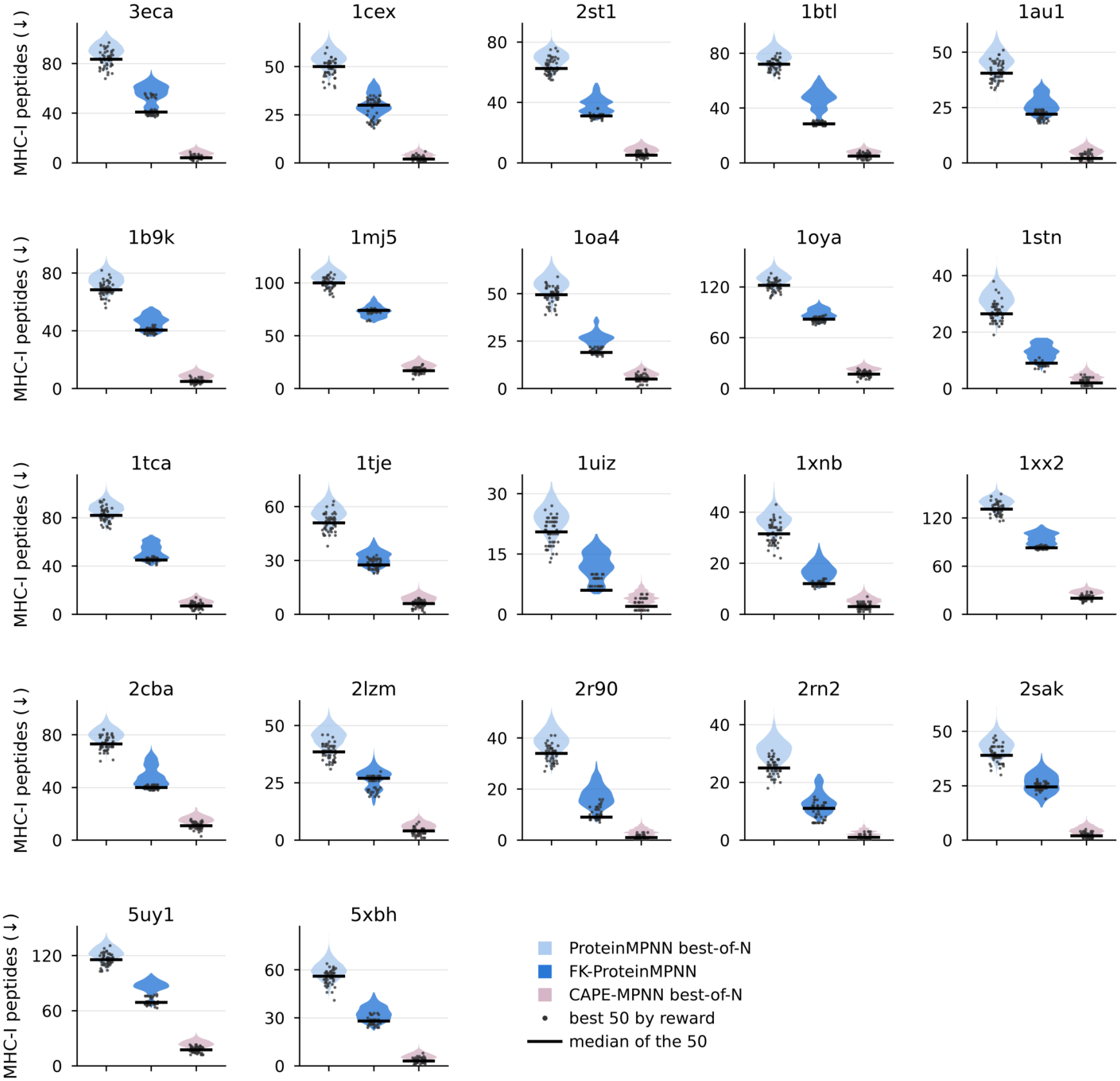
Comparison with CAPE-MPNN on MHC class I epitope depletion across all 22 benchmark targets. Number of predicted presented MHC-I peptides (↓) for the top 50 designs ranked by the NetMHCpan-4.2 [38] score (excluding MHCII). Comparison of best-of-*N* ProteinMPNN, FK-ProteinMPNN, and best-of-*N* CAPE-MPNN. Black horizontal bars indicate medians.

**Fig. A12.**
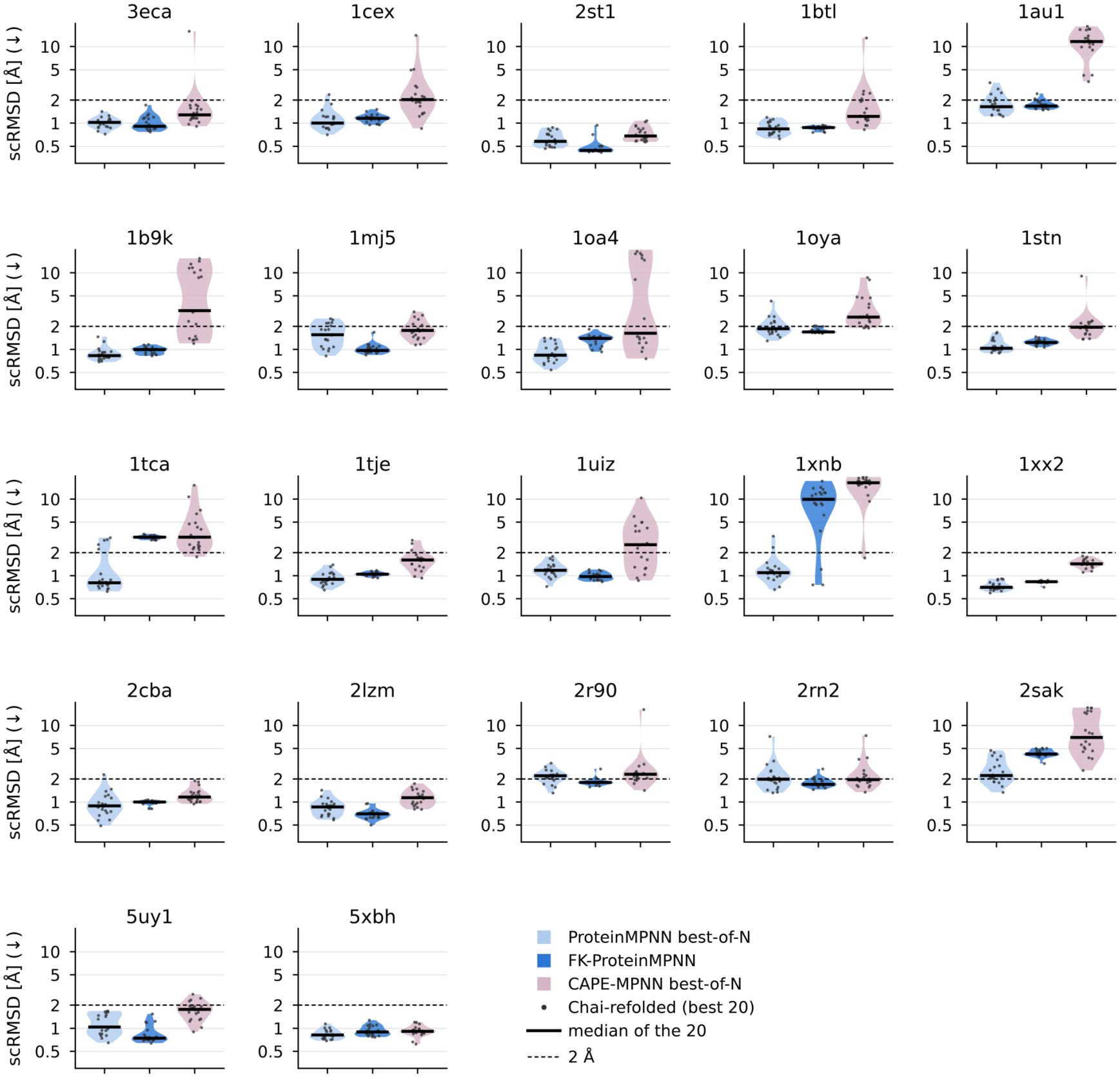
Structural consistency under MHC class I optimization across all 22 benchmark targets. Distribution of Chai-1 self-consistency RMSD (scRMSD, ↓) relative to the experimental crystal backbone structure for the same top 50 designs as in Figure A11. Comparison of best-of-*N* ProteinMPNN, FK-ProteinMPNN, and best-of-*N* CAPE-MPNN. Black horizontal bars indicate medians and dashed lines mark the 2 Å designability threshold.

